# Beyond gene silencing: *Paramecium* Piwi proteins load siRNAs permissively from diverse sources and diverge in endogenous functions

**DOI:** 10.64898/2026.12.29.777247

**Authors:** Marcello Pirritano, Franziska Drews, Yasan Karam, Janina Fuß, Martin Simon

## Abstract

Argonaute proteins form two clades that are thought to acquire their guides differently: AGO proteins typically load Dicer-generated duplexes and retain one strand, whereas animal PIWI proteins load single-stranded precursors. The ciliate *Paramecium* challenges this distinction, as it lacks AGOs and relies exclusively on PIWIs (Ptiwis) for diverse RNAi pathways. Upon dsRNA feeding, all four investigated Ptiwis associate with primary siRNAs, whose abundance correlates with silencing efficiency, whereas secondary siRNAs are enriched in nuclear Ptiwi14, which is dispensable for silencing. Both strands of Dicer-generated primary siRNAs are recovered from Ptiwis, but sense siRNAs preferentially carry non-templated 3′-uridines that are absent from 3′-methylated molecules, suggesting strand-specific maturation rather than stringent selection at loading. The same Ptiwis carry endogenous small RNAs that predominantly derive from highly expressed genes in sense orientation and include exon–exon junction reads, implicating spliced mRNAs as precursors. Yet, we find no evidence that these small RNAs repress their source transcripts. Only a non-coding RNA locus yields abundant, apparently Dicer-independent antisense siRNAs whose levels correlate inversely with transcript abundance. Thus, Ptiwis combine AGO-like and PIWI-like modes of guide acquisition, while their endogenous small RNA associations challenge the prevailing view of Argonaute proteins as primarily mediators of gene silencing.

## Introduction

RNA interference (RNAi) comprises a diverse set of regulatory mechanisms in which small RNAs guide Argonaute-family proteins to complementary nucleic acid targets by sequence-specific base pairing. Argonautes fall into two major clades, AGO and PIWI, which have traditionally been linked to distinct biological functions. AGO-clade proteins mainly mediate small interfering RNA (siRNA)- and microRNA (miRNA)-dependent gene regulation, whereas PIWI-clade proteins are best known for repressing transposons, particularly in animal germlines [1,2]. This distinction is not absolute: AGO proteins also take part in transcriptional regulation, alternative splicing and DNA double-strand break repair, and PIWI proteins can mediate both transcriptional and post-transcriptional silencing [2, 3]. Thus, the functional diversification of Argonaute proteins extends beyond the classical distinction between AGO- and PIWI-associated pathways.

Despite this diversity, AGO and PIWI proteins share a conserved architecture, including a PIWI domain structurally related to RNase H. In catalytically active Argonautes, this domain cleaves complementary RNA targets through a conserved catalytic motif, although some family members lack slicer activity [4]. A key difference between canonical AGO and PIWI pathways lies in the biogenesis and loading of their guides. AGO proteins typically incorporate one strand of a Dicer-generated small RNA duplex and must remove the passenger strand, which can involve Argonaute-mediated slicing. Passenger-strand removal and target cleavage can, however, be uncoupled: the *Caenorhabditis elegans* Argonaute RDE-1 requires catalytic activity for passenger-strand removal but not for subsequent target silencing [5]. Animal PIWI proteins, in contrast, generally bind small RNAs produced independently of Dicer and mostly load single-stranded precursors [6]. Whether these differences reflect intrinsic properties of AGO and PIWI proteins or adaptations to their respective biogenesis pathways remains an open question.

The unicellular ciliate *Paramecium* offers a suitable system to address this question. Unlike animals, *Paramecium* lacks recognizable AGO-clade proteins and relies exclusively on PIWI-clade Argonautes, termed Ptiwis, for small RNA-dependent processes during vegetative growth and sexual development [7]. It also lacks miRNAs [8], but possesses several siRNA pathways with distinct classes of small RNAs that act in genome rearrangement and gene regulation. Remarkably, these small RNAs are produced by Dicer or Dicer-like enzymes, so Ptiwis can function with Dicer-derived small RNAs despite their evolutionary relationship to animal PIWIs [9–11]. This raises the question of how Ptiwis accommodate small RNAs derived from double-stranded precursors and whether individual Ptiwis differ in their loading preferences or functions. Both aspects are poorly understood.

RNAi induced by the uptake of exogenous double-stranded RNA (dsRNA) is of particular interest in this context. Environmental RNAi, including RNAi by feeding, occurs in diverse organisms and allows exogenous RNA to trigger sequence-specific gene silencing [12]. In *Paramecium*, RNAi can be induced efficiently by feeding cells with *Escherichia coli* that express dsRNA corresponding to an endogenous gene, a procedure closely resembling that established in *C.elegans* [13, 14]. Despite this methodological similarity, the underlying mechanisms differ substantially. In both organisms, exogenous dsRNA triggers the production of primary (1°) siRNAs, which in turn promote the generation of secondary (2°) siRNAs from endogenous target transcripts. However, 2° siRNAs accumulate to high levels in *C.elegans*, whereas in *Paramecium* they are far less abundant than 1° siRNAs, suggesting different modes of siRNA amplification and target regulation [15–17]. The biogenesis of 1° siRNAs also differs. In *C.elegans*, exogenous dsRNA is a direct Dicer substrate [18]. In *Paramecium*, by contrast, recent findings show that the applied dsRNA is first replicated by the RNA-dependent RNA polymerases RDR1 and RDR2 before Dicer processing, so the 1° siRNA population comprises small RNAs derived from both the exogenous trigger and newly synthesized RNA [19]. These differences suggest that the recruitment and function of Argonaute proteins in feeding-induced RNAi may also differ between the two organisms.

Earlier work identified three Ptiwis, Ptiwi12, Ptiwi13 and Ptiwi15, as components of feeding-induced RNAi in *Paramecium* [7]. Their involvement was established through phenotypic analyses; their molecular functions, however, remain unresolved. In particular, it is unclear why several Ptiwis are required and whether they preferentially bind 1° or 2° siRNAs. Moreover, although numerous endogenous siRNA-producing loci have been identified [8, 20, 21], it is largely unknown which Ptiwis bind endogenous siRNAs and whether these contribute to endogenous gene regulation.

Here, we investigate the small RNA associations and functions of Ptiwi12/15, Ptiwi13 and Ptiwi14 during feeding-induced RNAi and in endogenous small RNA pathways. We find that 1° siRNAs are loaded largely redundantly into all four Ptiwis, whereas 2° siRNAs are mainly associated with Ptiwi14. Both strands of Dicer-generated siRNAs are recovered from Ptiwi complexes, and non-templated 3′-nucleotide additions are largely restricted to sense siRNAs, which argues against efficient guide-strand selection at the loading step. Unexpectedly, endogenous Ptiwi-associated siRNAs are mostly sense-oriented and derive from highly expressed genes, and a substantial fraction of them spans exon–exon junctions, which points to spliced mRNA as a source. Nevertheless, we found no evidence for widespread Ptiwi-mediated silencing of these genes. This raises the possibility that such small RNAs contribute to maintaining or tuning gene expression rather than repressing it. The only locus with a clear inverse relationship between antisense small RNA and transcript abundance is a non-coding RNA locus (Cluster22) that produces abundant, apparently Dicer-independent small RNAs. Together, our data indicate a functional diversification of PIWI-clade Argonautes in *Paramecium* and are at odds with a purely silencing-centred view of Argonaute-associated small RNAs.

## Materials and methods

### Cell culture, RNAi, transgenic cell lines, phylogeny

*Paramecium tetraurelia* cells of strain 51 were cultivated at 31 °C in wheat grass powder (WGP) medium supplemented with beta-sitosterol (0.8 mg/ml), as described before [22], with *Klebsiella planticola* as food. Before experiments, cells were age-synchronized by daily isolation lines (24 h) [23]. Autogamy was induced and its success was verified by DAPI staining, and autogamous cells were fed with fresh WGP. RNAi by feeding was performed with the *E.coli* strain HT115(DE3) transformed with a plasmid that carries a fragment of the target gene between two T7 promoters. To prepare dsRNA feeding medium, a culture of the transformed bacteria was inoculated from an overnight culture and grown to an OD595 of 0.4, when dsRNA production was induced with IPTG. After 2.5 h, the bacteria were harvested and resuspended in WGP medium. Young paramecia were transferred to the feeding medium and cultured at 31 °C until further processing [14]. To generate transgenic cell lines expressing tagged proteins of interest, young cells were transfected by macronuclear injection of linearized plasmids that carry the ORF of the protein under control of the calmodulin promoter [24]. Amino acid sequences of Ago/Piwi proteins were aligned with MUSCLE [25] and compared phylogenetically with the Phylogeny.fr OneClick pipeline [26]. Branch support was calculated with the approximate likelihood-ratio test [27].

### Immunostaining, antibodies and Western Blot

To determine the subcellular localization of Ptiwi12 and Ptiwi15, N-terminal GFP fusion proteins were expressed in *Paramecium*, and the GFP signal was enhanced by immunofluorescence with an anti-GFP antibody (Roche) [28]. In brief, 10,000 cells were washed once in Volvic water, starved for 30 min and transferred to 500 µl permeabilization buffer for 30 min. After addition of 7 ml fixation buffer, the cells were fixed for 10 min and washed twice in 2% BSA in TBST. Cells were incubated overnight with anti-GFP antibody (1:300, Roche), washed twice with 2% BSA in TBST and incubated for 1 h with a secondary antibody (Alexa Fluor 555-conjugated F(ab′)_2_ fragment, 1:3000, Thermo Fisher). After two further washes in 2% BSA in TBST, the cells were imaged. Expression of the Ptiwi-GFP fusion proteins was verified by Western blot with the same anti-GFP antibody as primary antibody and a peroxidase-conjugated anti-mouse IgG antibody (Jackson ImmunoResearch) as secondary antibody. A monoclonal anti-tubulin antibody (Sigma-Aldrich) was used as a loading control.

### Ptiwi immunoprecipitation

To analyse the small RNAs loaded by the four Ptiwis, transgenic cell lines expressing N-terminally FLAG-tagged Ptiwi12, Ptiwi13, Ptiwi14 or Ptiwi15 were used for RNA immunoprecipitation (RIP) with anti-FLAG M2 magnetic beads (Sigma-Aldrich), as described previously [29, 30]. In addition, 50 µl of the cleared lysate was transferred to 375 µl TRI Reagent LS (Sigma-Aldrich) for total RNA extraction. Expression of the FLAG-Ptiwi fusion proteins and their presence after RIP were verified by Western blot with the M2 anti-FLAG antibody (Sigma-Aldrich) as primary antibody and a peroxidase-conjugated anti-mouse IgG antibody (Jackson ImmunoResearch) as secondary antibody.

### RNA isolation and treatment

Total RNA from 50,000 cells and RNA from RIP samples was isolated with TRI Reagent (Sigma-Aldrich) according to the manufacturer’s instructions. To analyse 3′-terminal methylation of small RNAs, total RNA was supplemented with a spike-in oligonucleotide mix (0.05–25 amol of each oligonucleotide) and split into two aliquots of 20 µg. One aliquot was dissolved in 17.5 µl of 4.375 mM borax and 50 mM boric acid, pH 8.6, and 2.5 µl of 200 mM sodium periodate was added. After 10 min of incubation in the dark, 2 µl of glycerol was added and incubation was continued for another 10 min. The RNA was then purified on Sephadex G-25 columns (GE) and precipitated. The untreated control aliquot was precipitated immediately. Both samples were resuspended in 10 µl of water, and small RNAs of 18–30 nt were size-selected by denaturing PAGE before library preparation. The spike-in mix contained a methylated and a non-methylated synthetic RNA oligonucleotide in a 1:1 molar ratio and served to control periodate treatment (methylated: 5′-UAAUACUCACGAUCUCUGUACAU-3′; non-methylated: 5′-AAUAGAACUUGUGCUAAUGCUCC-3′). Small RNA libraries were prepared with the NEBNext Small RNA Library Prep Set for Illumina (New England Biolabs) according to the manufacturer’s instructions, with prolonged overnight 3′-adapter ligation and subsequent PAGE size selection of the libraries. For transcriptome analysis, DNase-treated RNA was used for poly(A) library preparation with the NEBNext Ultra II RNA Library Prep Kit for Illumina according to the manufacturer’s instructions. Northern blots were performed as described before [15], with two adjacent 50-nt oligonucleotides as strand-specific probes (ParameciumDB positions scaffold22: 564980–565029 and 565030–565079, 5′-end-labeled with T4 polynucleotide kinase and [gamma-³²P]ATP (3000 Ci/mmol). RNAi against Dicers and Dcl was described in [31].

### Sequencing and analyses

Sequencing was carried out on a NovaSeqX platform (Illumina). De-multiplexed reads were trimmed with Trim Galore, which uses Cutadapt [32, 33], and read quality was assessed with FastQC and MultiQC [34, 35]. To characterize the mapping behaviour of RIP reads, reads were mapped consecutively to templates representing different RNA classes and to the *Paramecium* genome with Bowtie [36], allowing no mismatches and no multi-mapping. Reads were counted and read-length distributions exported with the built-in tools of Geneious Prime 2025 (http://www.geneious.com). For transcriptome analysis, reads were mapped with Bowtie2 [37] and gene expression was quantified with Geneious Prime 2025. Differential expression was analysed with the DESeq2 plug-in [38] for Geneious, which was also used to compare small RNA expression at SRCs between periodate-treated and untreated RNA samples. Sequencing data are available in the ArrayExpress database ( http://www.ebi.ac.uk/ arrayexpress ) under accession numbers E-MTAB-18124, 18127, 18128, 18129.

### sRNA sequence logos, non-templated nucleotides and overlap analysis

For sequence logos, mapped reads of 22 and 23 nt were extracted and sequence logos were generated with WebLogo [39]. Non-templated nucleotides added to siRNAs were analysed with a modified version of a custom Snakemake pipeline (original: https://github.com/greenjune-ship-it/untemplated-nucleotides-search; modified scripts: https://zenodo.org/records/17896661). In brief, reads were mapped to the template with Bowtie [36] without mismatches. Mapped reads were extracted, sense and antisense reads were separated and sequence logos were generated for each read length of interest with WebLogo [39]. Reads that mapped to the template were considered unmodified. In a second iteration, unmapped reads were trimmed by one base from the 3′-end with Cutadapt [32], and mapping and logo generation were repeated. Reads that mapped in this iteration were considered to carry one non-templated nucleotide. The procedure was repeated four times in total, which allowed the analysis of up to three non-templated nucleotides. Overlaps between small RNAs in the Ptiwi-RIP data were analysed with the siRNA and piRNA overlap signature prediction tool [40]. Secondary structures of the Cluster22 sequence, used to interpret the structured coverage track, were predicted with RNAfold [41, 42].

### SRC analysis

To analyse the SRCs loaded into the different Ptiwis, we used several approaches. To obtain an unbiased view of SRC composition, Ptiwi-RIP reads were mapped to the *Paramecium* genome and known SRCs from the vegetative state [8] were quantified with the RAPID pipeline [43]. The similarity of RIPs and replicates was then analysed by principal component analysis and heatmaps in R. To characterize the SRCs loaded by each Ptiwi, we predicted clusters de novo from the Ptiwi-RIP reads. Reads from the replicates of each RIP were merged and reads of the length of interest were extracted (23 nt for Ptiwi13 and Ptiwi14, 22–23 nt for Ptiwi12 and Ptiwi15). Reads were subsampled to the lowest read count, and clusters were predicted with ShortStack [44, 45] with a minimum coverage of 50 for cluster definition. Predicted clusters were intersected with the genomic coordinates of previously described vegetative clusters [8] to identify known clusters loaded by the different Ptiwis and newly predicted clusters. Antisense ratios of previously described and newly predicted SRCs were calculated from Ptiwi-RIP data and total RNA data with RAPID [43]. Gene expression data for the association of SRCs with genes were taken from [46] (serotype 51A, cultured under identical conditions). For the calculation of sRNA and mRNA fold changes during Ptiwi silencing, ND169 silencing served as control and reference. For overlap analysis, cluster identifiers were compiled per sample, separately for GSRC clusters and intergenic clusters. Clusters were matched between samples by identical cluster ID; empty entries were removed, and no sample contained duplicate IDs. To identify mRNA-derived small RNAs, reads were mapped to a database of exon–exon junction sequences of the corresponding genes as desribed in [8]. For strand-bias categories, only GSRCs with at least 50 reads were considered; sense and antisense GSRCs were defined by an antisense fraction of 0–0.1 and 0.9–1, respectively, in all replicates. To separate GSRCs with a distinct 23-nt peak, we calculated R = reads at 23 nt / (reads at 18–21 nt + reads at 24–26 nt) from the read-length distribution of each GSRC and classified GSRCs with R *≥* 1 as 23-nt peak clusters. Graphs were generated with the assistance of Claude (Opus 5.5; Anthropic, 2026), using the Claude Science plugin. Claude wrote and executed Python code (pandas 3.0.5, matplotlib 3.11.2) on the author’s data tables; all calculations were documented as formulas in Excel workbooks and checked by the author.

## RESULTS

### Ptiwi12 and 15 localize in the cytosol

Two distinct RNAi pathways operate in *Paramecium* during vegetative growth: one is triggered by the injection of truncated transgenes, the other by feeding bacteria that produce double-stranded RNA (dsRNA) (Fig. 1A). Both pathways involve Ptiwi proteins acting together with Dicer to produce 1° siRNAs (reviewed in [11]). Earlier studies of vegetative Ptiwis focused on Ptiwi13 and Ptiwi14 because of their role in transgene-induced silencing, where both Ptiwi13 and 14 load 1° and 2° siRNAs [29]. How Ptiwis relate to Dicer-mediated siRNA production is still unclear, however. In particular, it is unknown whether they contribute to strand selection, as Argonaute proteins do in other systems. To obtain a more complete picture of the Ptiwis involved in vegetative RNAi, we first examined Ptiwi12 and Ptiwi15. Both had been assigned to the dsRNA-feeding pathway by phenotypic analyses [7], in which cells were co-fed with bacteria producing dsRNA against a reporter gene and against the respective Ptiwi gene. Loss of reporter silencing upon Ptiwi depletion served to assign individual Ptiwis to distinct RNAi pathways. Molecular evidence for the specific roles of Ptiwi12 and Ptiwi15 in this pathway is still lacking. Ptiwi12 and Ptiwi15 are closely related ohnologs that arose in the most recent whole-genome duplication of the *Paramecium aurelia* complex [47]. Phylogenetic analysis indicates that they have diverged from the other *Paramecium* Ptiwis, which are more similar to the *C.elegans* Argonautes involved in dsRNA feeding (Fig. 1B). In *C.elegans*, RDE-1 loads 1° and SAGO-1/2, among others, load 2° siRNAs in a mutually exclusive manner. An extended phylogenetic analysis that includes additional nematode proteins further supports the clustering of RDE-1 with the corresponding *Paramecium* Ptiwis (Supplementary Fig. S1). GFP-tagged Ptiwi12 and Ptiwi15 localized predominantly to the cytosol (Fig. 1C, D). Together with the published localization of Ptiwi13 and Ptiwi14, this provides the basis for a comparative analysis of all four Ptiwis implicated in vegetative RNAi: Ptiwi12, Ptiwi13, Ptiwi14 and Ptiwi15. Ptiwi13 and Ptiwi14 have been linked to transgene-induced silencing, and Ptiwi12, Ptiwi13 and Ptiwi15 have also been implicated in the dsRNA-feeding pathway. Notably, Ptiwi14, whose function has so far been linked specifically to transgene-induced silencing, is the only one of these four proteins reported to localize to the macronucleus (Mac) (Fig. 1D) [29].

**Fig 1.**
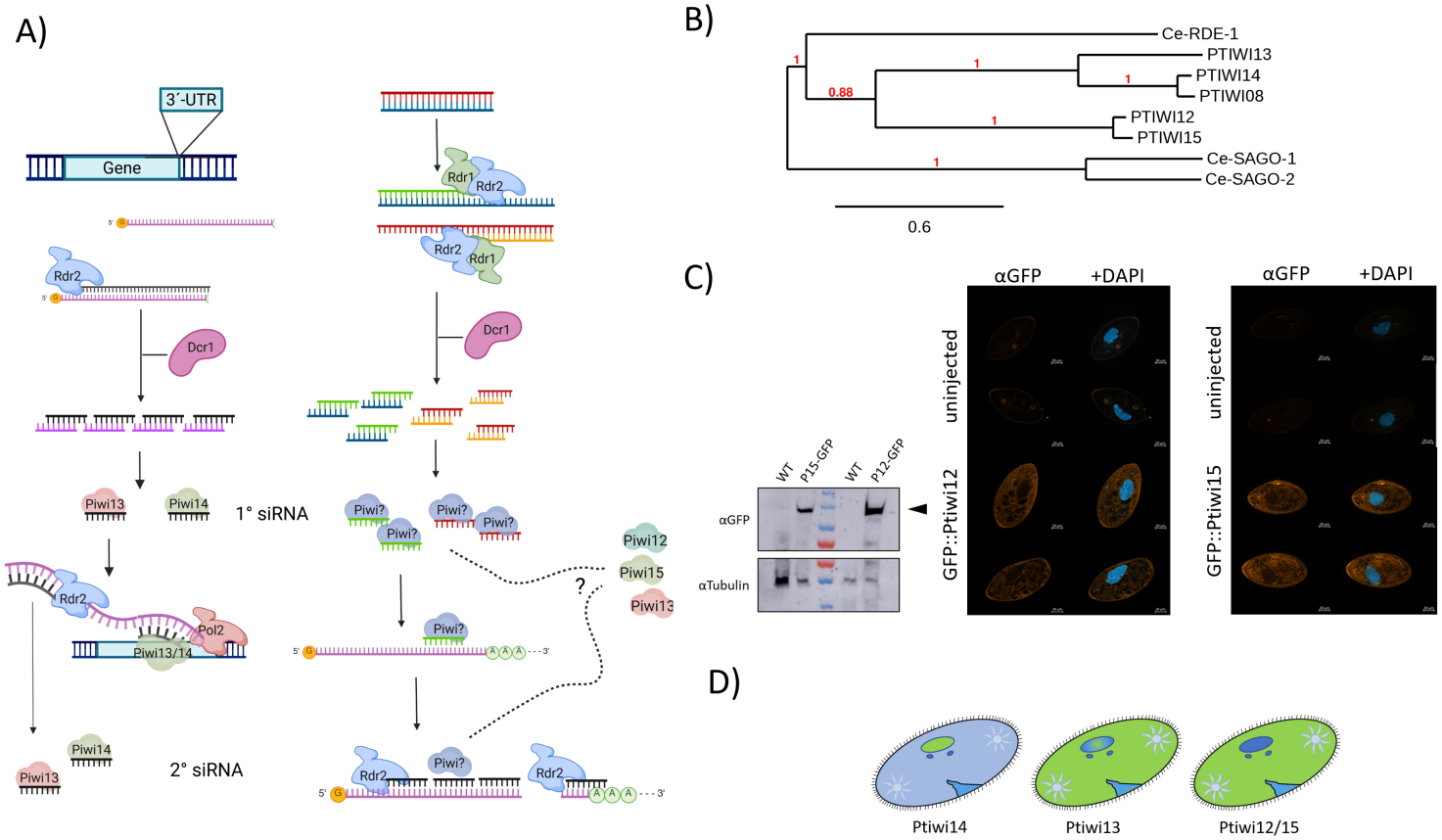
Overview and localization of Ptiwi proteins. (A) Schematic overview of the two RNAi pathways in *Paramecium* triggered by Mac injection of truncated transgenes or by feeding of exogenous dsRNA, with the Ptiwis involved in each pathway. (B) Phylogenetic tree of the four vegetative Ptiwis studied here (Ptiwi12, Ptiwi13, Ptiwi14 and Ptiwi15), the developmentally expressed Ptiwi08, which is closely related to Ptiwi14, and the *C.elegans* Argonautes RDE-1 and SAGO-1/2. Approximate likelihood-ratio support values are shown in red. (C) Subcellular localization of Ptiwi12 and Ptiwi15 by immunofluorescence microscopy of GFP-tagged fusion proteins. Left: Western blot confirming expression of GFP::Ptiwi12 and GFP::Ptiwi15; tubulin serves as loading control. (D) Schematic summary of the subcellular localization of the four vegetative Ptiwis. The localization of Ptiwi12 and Ptiwi15 is based on panel C, that of Ptiwi13 and Ptiwi14 was adapted from [29].

### All four Ptiwis load primary 1° siRNAs, while only Ptiwi14 is enriched for 2° siRNAs

We began the functional characterization of the four Ptiwis in the dsRNA-feeding pathway with a methodological question: does the amount of dsRNA delivered correlate with the phenotype? If, for instance, dsRNA is supplied in vast excess, the resulting siRNAs may not reflect the populations that are functionally involved in silencing, and siRNAs recovered by Ptiwi immunoprecipitation might not identify those relevant to the phenotype. We therefore fed cells serial dilutions of dsRNA-producing bacteria. Lower trigger amounts produced progressively weaker silencing phenotypes (Fig. 2A, B), and the abundance of 1° siRNAs followed the phenotype and amount of trigger RNA. The ratio of 2° to 1° siRNAs, in contrast, was inversely related to the phenotype, meaning relatively more 2° siRNAs in weak silencing. This unexpected result may reflect residual target mRNA, which can serve as a template for 2° siRNA production (Fig. 2A). Standard feeding conditions therefore do not supply dsRNA in vast excess; rather, the full amount of 1° siRNAs appears to be required for efficient gene silencing.

**Fig 2.**
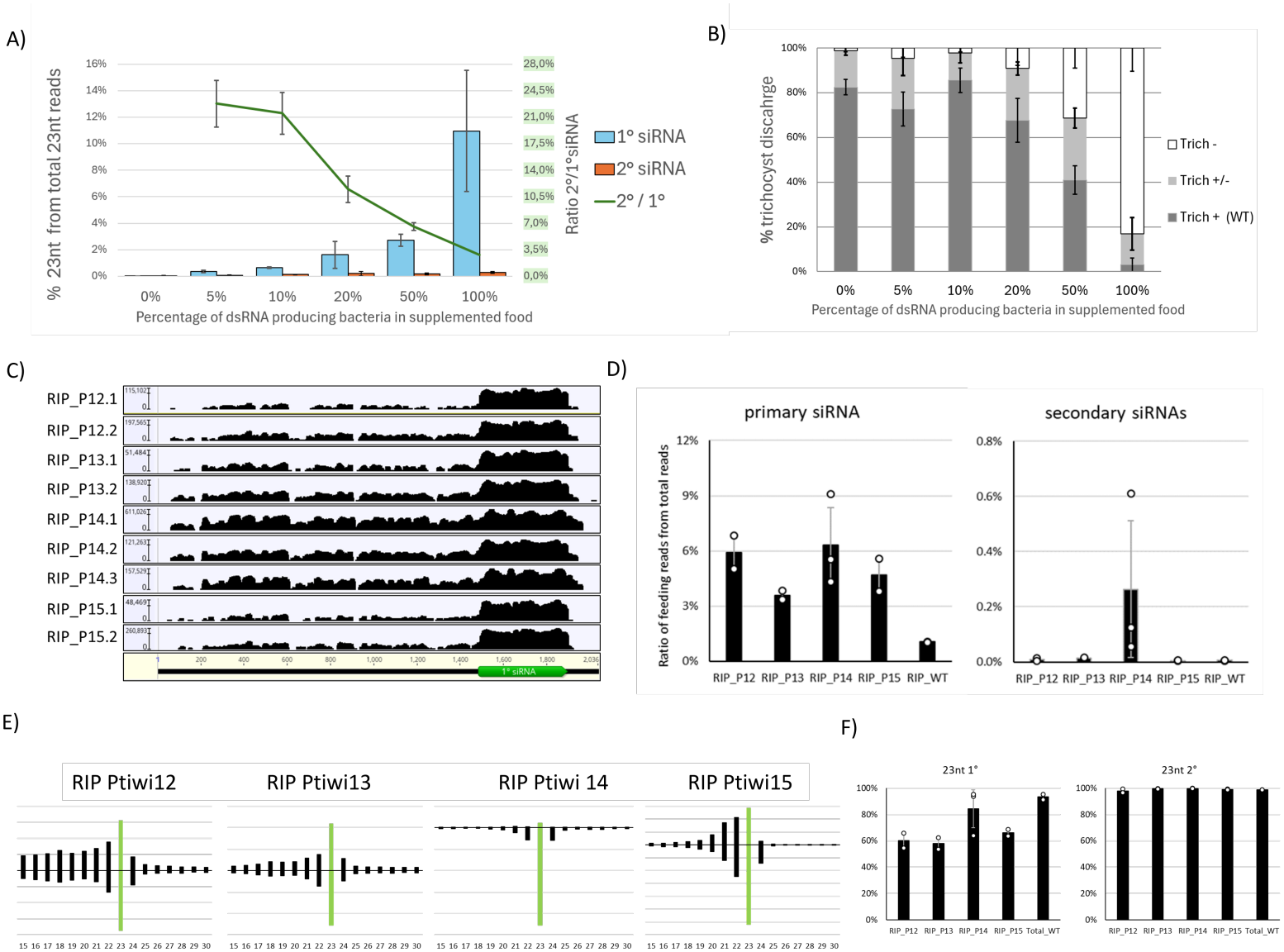
Differential loading of 1° and 2° siRNAs. (A, B) siRNAs and RNAi efficiency after feeding of different amounts of dsRNA trigger. (A) Percentage of ND169-mapping 23-nt siRNA reads among all 23-nt reads in RNAi cultures fed with dilutions of dsRNA-producing bacteria (100%, undiluted feeding bacteria; 0%, no dsRNA trigger). Bars show 1° and 2° siRNAs; the line shows the ratio of 2° to 1° siRNAs (right axis). (B) Silencing phenotypes across the dilution series, classified by trichocyst discharge: wild-type discharge (Trich+), intermediate discharge (Trich+/-) and no discharge (Trich-). (C) Read coverage of Ptiwi-associated small RNAs recovered by RIP from dsRNA-fed cultures, mapped to the target mRNA (ND169; log-scale). The region corresponding to 1° siRNAs is highlighted in green in the annotation below; reads outside this region represent 2° siRNAs. (D) Relative abundance of 1° and 2° siRNAs among all sequenced reads in the Ptiwi-RIP samples and in a mock RIP from wild-type cells. Bars show the mean ± s.d. of two biological replicates (three for Ptiwi14); white dots show individual replicates. (E) Read-length distributions of 1° and 2° small RNAs in individual replicates of the Ptiwi-RIP samples. (F) Antisense fractions of 1° and 2° feeding-associated 23-nt siRNAs and 22-nt small RNAs in the Ptiwi-RIP samples and in a wild-type total RNA control. Bars show the mean ± s.d. across replicates; white dots show individual replicates.

We next asked why three Ptiwis are required for the response to ingested dsRNA and whether they differ in the siRNAs they bind. We expressed FLAG-tagged Ptiwis and exposed the cells to bacteria producing dsRNA against the reporter gene ND169, which is required for trichocyst discharge. Ptiwi14 served as a control because this nuclear Ptiwi has not been implicated in the dsRNA-feeding pathway [7]. We performed Ptiwi RNA immunoprecipitations (RIPs) in two independent biological replicates, and in three for Ptiwi14. Fig. 2C shows coverage tracks of the resulting small RNA libraries on the ND169 gene. Reads from the region targeted by the ingested dsRNA were counted as 1° siRNAs, and reads mapping outside this region as 2° siRNAs. All four Ptiwis, including Ptiwi14, were associated with 1° siRNAs (Fig. 2D). This was unexpected because Ptiwi14 is not required for feeding-induced silencing. Even more surprisingly, only Ptiwi14 was clearly enriched for 2° siRNAs (Fig. 2D). A closer look at the feeding-associated siRNAs showed that Ptiwi12, Ptiwi13 and Ptiwi15 bind both sense and antisense 1° siRNAs (Fig. 2E, F). The characteristic 23-nt length was most prominent for Ptiwi13 and Ptiwi14 and less pronounced for Ptiwi12 and Ptiwi15. Data from the additional replicates and Western blots confirming Ptiwi enrichment are shown in Supplementary Fig. S2A–C. Bulk small RNA analyses have shown that 1° siRNAs generated during dsRNA feeding have no antisense strand bias and derive from both strands of the target sequence [31]. Our data show that both sense and antisense 1° siRNAs also associate with the Ptiwis relevant for the phenotype. This is notable because all four Ptiwis contain the conserved DEDH tetrad in their PIWI domain, which has been implicated in strand selection [29]. Despite this motif, the phenotype-relevant Ptiwis do not appear to bind 1° siRNAs from only one strand.

### Sequence features of Ptiwi-bound siRNAs and a possible link between RNAi pathways

We next examined sequence preferences in sense and antisense reads from the Ptiwi-RIPs and generated sequence logos for 23-nt siRNAs and, in addition, for 22-nt reads. We included the latter because our initial analyses, and the results presented below, indicated an enrichment of this length in Ptiwi12 and Ptiwi15. Bulk small RNA-seq libraries of the corresponding input samples showed no sequence preference in either sense or antisense reads (Supplementary Fig. S2D, E), consistent with earlier analyses of non-transgenic cultures [19]. In the Ptiwi13 and Ptiwi14 RIPs, 23-nt antisense reads had a weak 5′-U preference (Fig. 3A). Ptiwi12 and Ptiwi15 showed a 5′-U preference in 22 and 23-nt antisense reads and in 22-nt sense reads. A slight preference for 3′-U or 3′-C occurred only among 23-nt antisense reads. 2° siRNAs showed a distinct pattern. In the Ptiwi14 RIPs they were almost exclusively 23-nt antisense reads (Fig. 2E, F) with a moderate 5′-U bias and a weaker 3′-U preference (Fig. 3B). This signature closely resembles that of the 2° siRNAs loaded into Ptiwi14 during transgene-induced silencing [29]. The two pathways differ in their 1° siRNAs, however: transgene-induced 1° siRNAs have a strong 5′-U bias, whereas feeding-induced 1° siRNAs bound by Ptiwi14 do not (Fig. 3A). 2° siRNAs of both pathways share an exclusively antisense orientation. Ptiwi14 may therefore load 2° siRNAs at a point where distinct Ptiwi-dependent RNAi pathways cross. How these 2° siRNAs are produced and what they do is unknown. We then analysed the overlap between siRNA reads recovered in the different Ptiwi-RIPs, focusing on the 21-nt overlap expected for Dicer cleavage products of 23-nt siRNAs. A prominent peak at this position was present in nearly all Ptiwi-RIPs (Fig. 3C), whereas Ptiwi14 varied more between its three biological replicates. These data are consistent with the loading of both strands of Dicer-derived siRNA duplexes into Ptiwis, although the evidence is less consistent for Ptiwi14. Differences between sense and antisense reads became clearer when we analysed the 23+3nt fraction, which consists of reads with up to three non-templated 3′-nucleotides. This fraction showed pronounced 3′-uridine tails specifically on sense siRNAs (Fig. 3D; additional replicates in Supplementary Fig. S2F).

**Fig 3.**
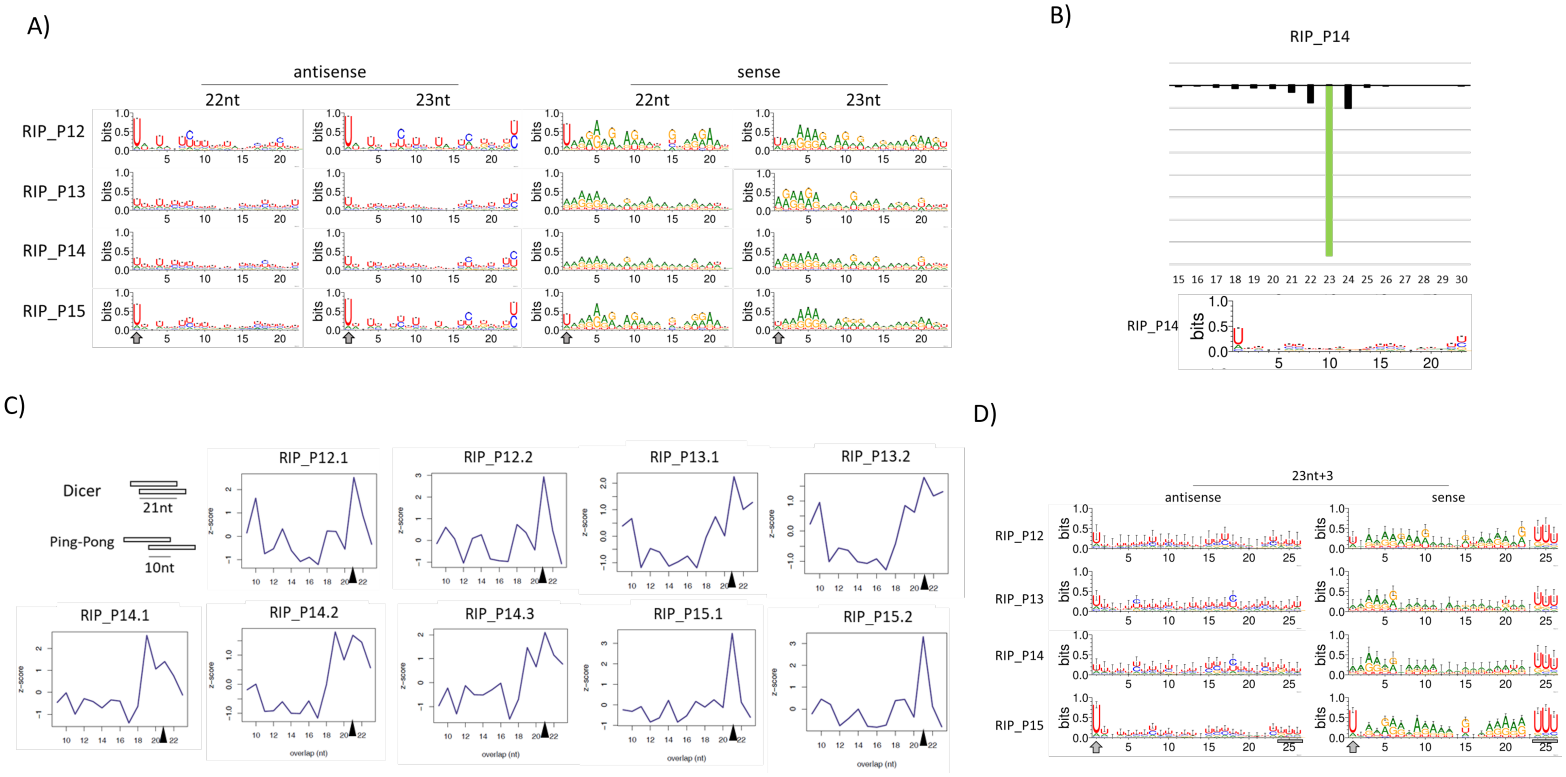
5′- and 3′-features of Ptiwi-loaded feeding-associated siRNAs. (A) Sequence logos of 22-nt and 23-nt 1° feeding-associated small RNAs from the Ptiwi-RIP samples, separated by sense or antisense orientation relative to the target gene. The putative 5′-U is marked by a gray arrow below each logo. (B) Read-length distribution and sequence logo of 23-nt 2° feeding-associated siRNAs recovered from the Ptiwi14 RIP. (C) Overlap analysis of 23-nt siRNAs from the Ptiwi-RIP samples to detect signatures of Dicer processing (21-nt overlap, black arrowhead) and ping-pong amplification (10-nt overlap). (D) Sequence logos of Ptiwi-associated small RNAs with non-templated nucleotide additions. The analysis includes 26-nt reads from the Ptiwi-RIP samples, which consist of a 23-nt siRNA with three non-templated nucleotides at the 3′-end. The putative 5′-U is marked by a gray arrow and the three non-templated positions by a gray bar below each logo.

Sense and antisense siRNAs therefore appear to undergo different 3′-end processing, which points to a mechanism that distinguishes the two strands. Because these modified siRNAs were recovered from Ptiwi-RIPs, the non-templated nucleotides are present on Ptiwi-associated siRNAs. A so far unidentified terminal nucleotidyl transferase (TNTase) may be responsible. Which enzyme adds the nucleotides, and when relative to Ptiwi loading, remains to be determined.

### 3′-uridylation, 3′-methylation and strand selection

We have previously shown that 1° siRNAs are a mixture of products made by RNA-dependent RNA polymerases (RDRs) and siRNAs generated directly from the exogenous dsRNA trigger [19]. To examine the 3′-terminal 2′-O-methylation of these populations, we applied periodate oxidation before 3′-adapter ligation. The amount of small RNA recovered from Ptiwi immunoprecipitations was too small for this analysis, so we used bulk RNA from cells fed with nanoparticles containing heteroduplex dsRNA, as described previously [19]. The mismatches introduced into the trigger allow siRNAs of different origins to be distinguished (Fig. 4A). To monitor oxidation efficiency, we added a 3′-methylated and an unmethylated spike-in oligonucleotide to the RNA samples before treatment, in three independent replicates. The methylated spike-in was strongly enriched in the periodate-treated libraries (Fig. 4B), which confirms efficient oxidation. The composition of the feeding-associated siRNA populations was not obviously altered by the treatment (Fig. 4C), and all siRNA classes were enriched in the treated samples in all three replicates (Fig. 4D). All classes of feeding-associated siRNAs therefore contain a fraction of molecules with a 3′-terminal modification consistent with 2′-O-methylation. We cannot conclude that all molecules of a class are methylated. The enrichment was about twofold, compared with more than fourfold for the methylated spike-in, so the modification may be present only on a subset of siRNAs. Non-templated uridine additions to sense siRNAs were no longer detectable after periodate treatment (Fig. 4E).

**Fig 4.**
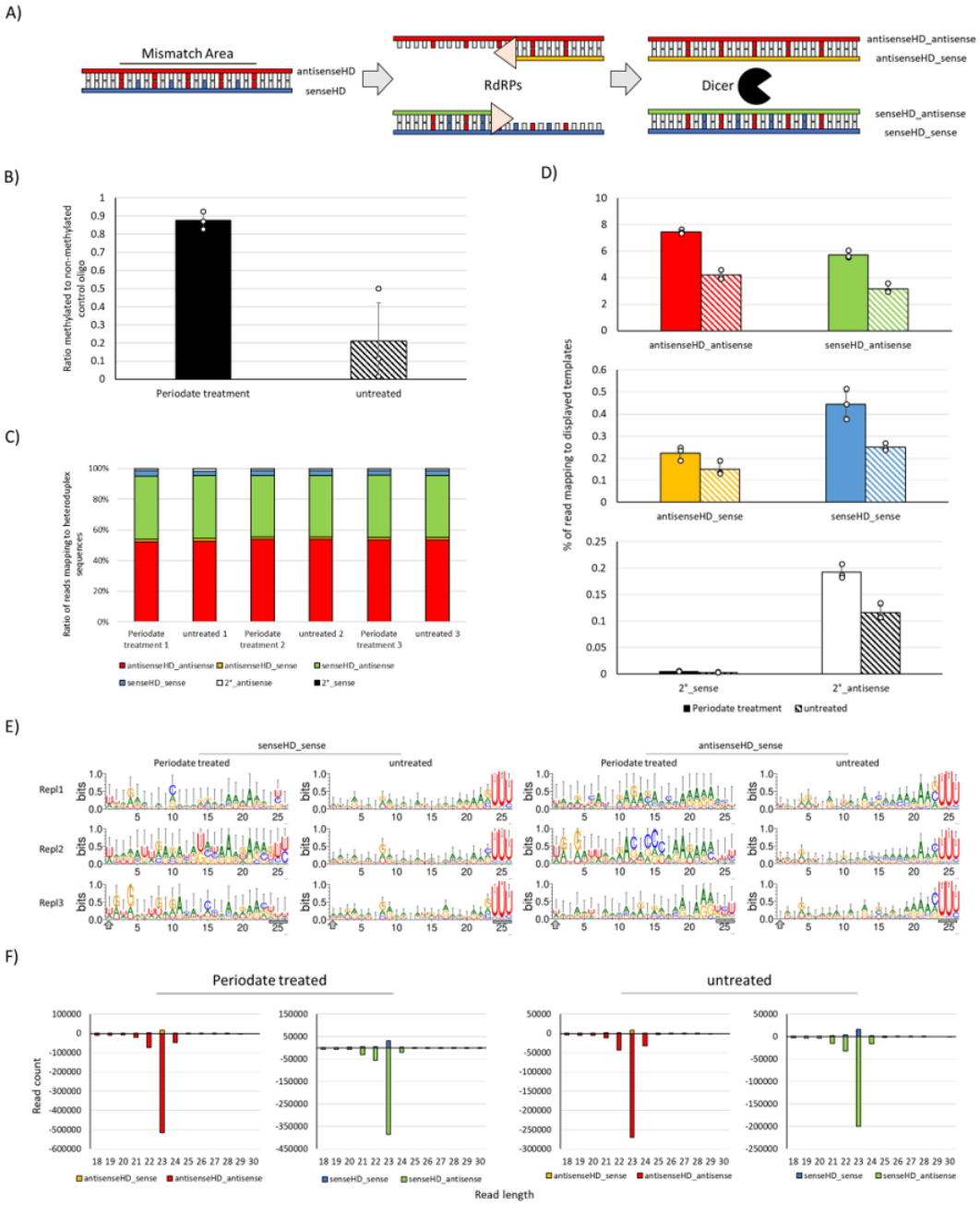
3′-end modifications of feeding-associated small RNAs. (A) Heteroduplex dsRNA approach to distinguish the individual strands of the exogenous dsRNA (red and blue) from RDR products (green and yellow). (B) Spike-in oligonucleotides to assess the efficiency of periodate treatment: fraction of reads from the 3′-methylated oligonucleotide among the combined reads of the methylated and non-methylated oligonucleotides added to the RNA samples. A value of 1 indicates reads exclusively from the methylated oligonucleotide. Bars show the mean ± s.d. of three replicates per condition; white dots show individual values. (C) Distribution of reads derived from the four possible heteroduplex-derived strands and from sense or antisense 2° siRNAs, in three replicates each with and without periodate treatment. (D) Abundance of reads mapping to each of the four heteroduplex-derived strands, normalized to the total number of reads. (E) Non-templated nucleotide additions and sequence logos of the two sense heteroduplex-derived strands. Logos show 26-nt reads consisting of a 23-nt siRNA with three non-templated nucleotides, with and without periodate treatment. The putative 5′-U is marked by a gray arrow and the three non-templated positions by a gray bar below each logo. (F) Read-length distributions of small RNAs from the four heteroduplex-derived strands with (left) and without (right) periodate treatment. Negative values indicate antisense reads, positive values sense reads.

Tailed molecules are thus unmethylated, which is consistent with conserved 3′-terminal 2′-O-methylation of small RNAs in plants and animals, protecting them from 3′-end uridylation and subsequent degradation [48, 49]. Finally, Fig. 4F shows the read-length distribution of siRNAs with and without periodate treatment.

Taken together, these data indicate that both sense and antisense siRNAs are loaded into Ptiwis and that the feeding-associated siRNAs include populations with a 3′-terminal modification. *Paramecium* Hen1 has been reported to interact with Ptiwi08 during development [20]. Hen1 may therefore also associate with Ptiwis during vegetative RNAi and methylate siRNAs after loading rather than modify siRNA duplexes before loading, but we have no data on this. In addition, the 3′-uridylation of sense siRNAs recovered from Ptiwi-RIPs suggests that strand-specific 3′-end processing is associated with Ptiwi-bound siRNAs. Such differential modification could contribute to strand selection during loading or retention, although the moderate antisense enrichment in the RIPs shows that it does not result in strict strand discrimination. We therefore propose that strand selection in *Paramecium* is not an absolute discrimination at initial loading but may involve differential 3′-end modification and subsequent stabilization or retention of the two siRNA strands.

### Ptiwis load endogenous siRNAs from various sources

Another open question concerns the involvement of Ptiwis in endogenous siRNA pathways. Because dsRNA feeding interferes with the accumulation of endogenous siRNAs [50], we performed a second set of Ptiwi-RIPs without feeding-associated dsRNA (two replicates for Ptiwi12, Ptiwi13 and Ptiwi15 and three for Ptiwi14). We mapped reads to loci encoding different classes of RNA. Fig. 5A shows the read-length distributions of these classes. Ptiwi14 had a strong preference for 23 nt, which was much weaker for Ptiwi13, whereas Ptiwi12 and Ptiwi15 showed broad distributions, mainly from 20 to 23 nt (replicates in Supplementary Fig. S3A). Suppl. Fig. S3B shows percentages of reads in the individual RIPs that map to each class, which was consistent between replicates.

**Fig 5.**
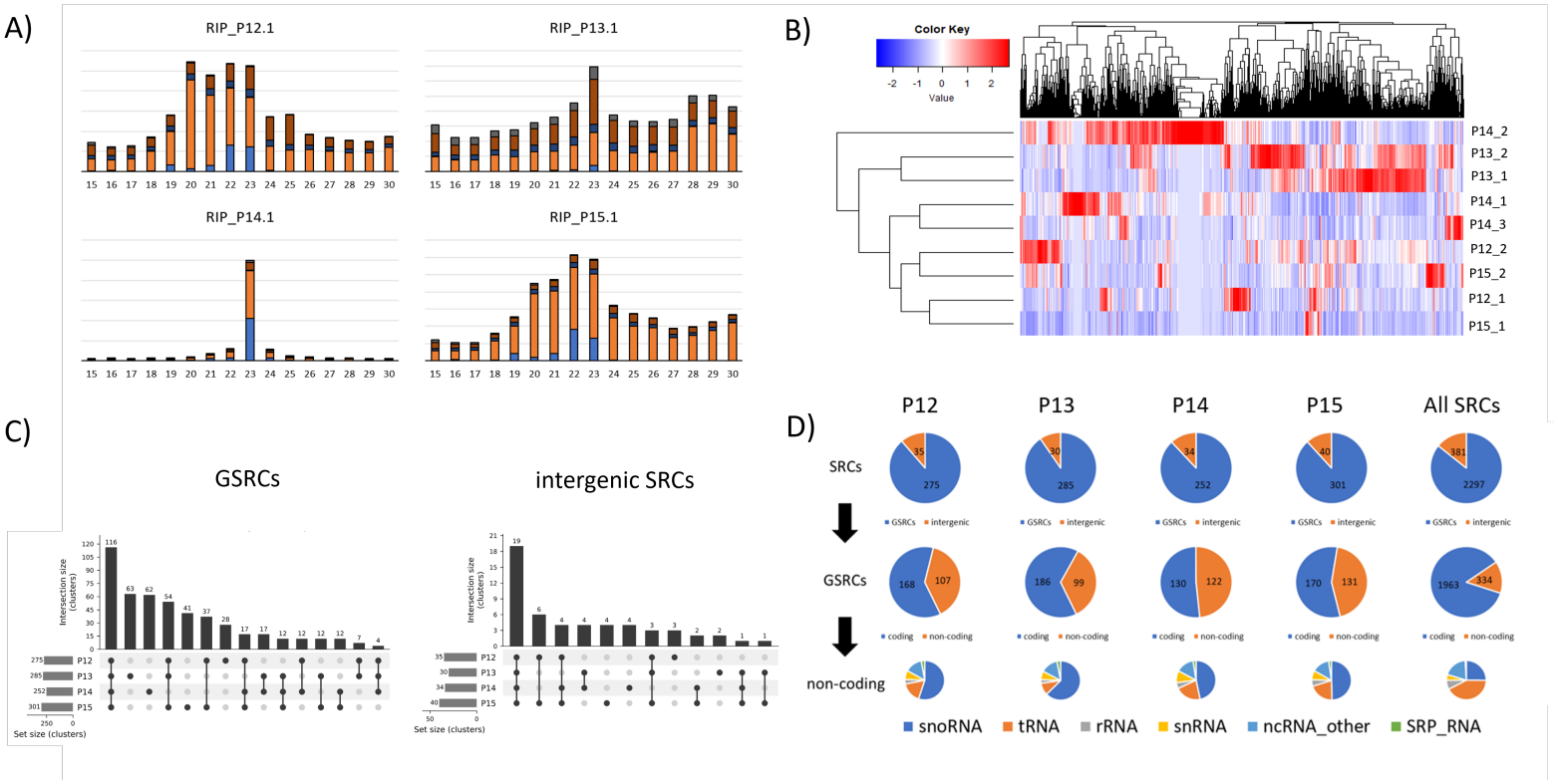
SRC reads in Ptiwi RNA IPs. (A) Read-length distribution of Ptiwi-associated small RNAs mapped to different genomic templates. One representative replicate of each Ptiwi RIP is shown, and read counts for each template category are color-coded across length classes. (B) Heatmap of SRC abundance in the Ptiwi-RIP samples, based on TPM-normalized counts of 23-nt siRNAs mapping to individual SRCs. Please note that RIPs were done without dsRNA feeding. (C) Overlap of GSRC and intergenic clusters between Ptiwi-RIPs. UpSet plot of 494 unique GSRC clusters. Vertical bars show the number of clusters in each exclusive intersection; filled dots below mark the samples in that intersection. Horizontal bars show the total number of clusters per sample. 116 clusters were detected in all four samples. (D) SRCs identified by de novo small RNA cluster prediction in the individual Ptiwi-RIP samples, classified by their genomic association with protein-coding genes, non-coding RNA genes or intergenic regions. SRCs associated with non-coding RNA genes are further subclassified. The distribution of all identified SRCs is shown for comparison.

In this and the preceding analysis, we paid special attention to a single SRC, Cluster22, named after its location on scaffold 22. Because this SRC has been shown to produce large numbers of small RNAs [20, 31], we quantified its small RNAs separately from those of the other SRCs. Ptiwi13 showed a high percentage of reads in the “other Mac” fraction, which contains all reads that map to the Mac genome but not to the defined clusters. Ptiwi12, Ptiwi15 and Ptiwi14 had similar Cluster22 shares, whereas Ptiwi13 showed the weakest preference for Cluster22.

To dissect individual SRCs, we used the previously defined SRCs [8, 20] and to complete this list, we predicted clusters *de novo* with ShortStack from the Ptiwi-RIP data, because an enrichment of siRNAs in Ptiwis should allow new clusters to be identified. In addition to the 2609 known clusters, we found 70 new clusters that do not overlap with previously characterized coordinates. We mapped the Ptiwi-RIP reads to these SRCs and used clustering heatmaps to identify Ptiwi preferences for individual SRCs. Fig. 5B shows this analysis for 23-nt reads. Ptiwi12 and Ptiwi15 replicates cluster together, as expected for two highly similar ohnologs. The loading preference of Ptiwi13 is more distinct, and Ptiwi14 again shows more variation, which is also visible in the PCA plots (Supplementary Fig. S3C). We then asked whether the Ptiwis load distinct or overlapping sets of GSRCs. About a quarter of all GSRCs detected in the Ptiwi-RIPs (116 of 494 clusters) were found in all four Ptiwis (Fig. 5C). Some clusters were associated with only one Ptiwi, but a substantial core set of GSRCs is shared by all four proteins. This resembles the largely overlapping loading of feeding-associated 1° siRNAs described above. The comparatively few intergenic SRCs showed a similar pattern (Fig. 5C).

We next characterized the nature of the SRCs loaded into the Ptiwis. Fig. 5D shows a hierarchical classification of the Ptiwi-associated SRCs. We first classified SRCs as genic or intergenic, then divided the genic SRCs (GSRCs) into coding and non-coding RNAs and classified the non-coding fraction further. Only a small fraction (about 10%) of all SRCs and GSRCs is loaded into the four Ptiwis investigated, and we found no pronounced differences between the Ptiwis at any classification level.

### No evidence that SRC-associated small RNAs regulate gene expression in cis

We next asked whether Ptiwi-associated endogenous small RNAs contribute to gene regulation, as the Ptiwis do in the dsRNA-feeding pathway. We began with the small RNAs themselves and examined the strand bias of Ptiwi-associated siRNAs, comparing antisense fractions in the Ptiwi-RIP samples with those in the corresponding input RNA. With few exceptions, SRCs consisted mainly of sense-oriented siRNAs (Fig. 6A), that is, of the same strand as the coding mRNA of the associated gene. This bias was even stronger for SRCs associated with Ptiwi12, Ptiwi13 and Ptiwi15. Ptiwi14 was an exception: its coding SRCs had approximately equal fractions of sense and antisense siRNAs, and its non-coding SRCs showed a similar but weaker tendency.

**Fig 6.**
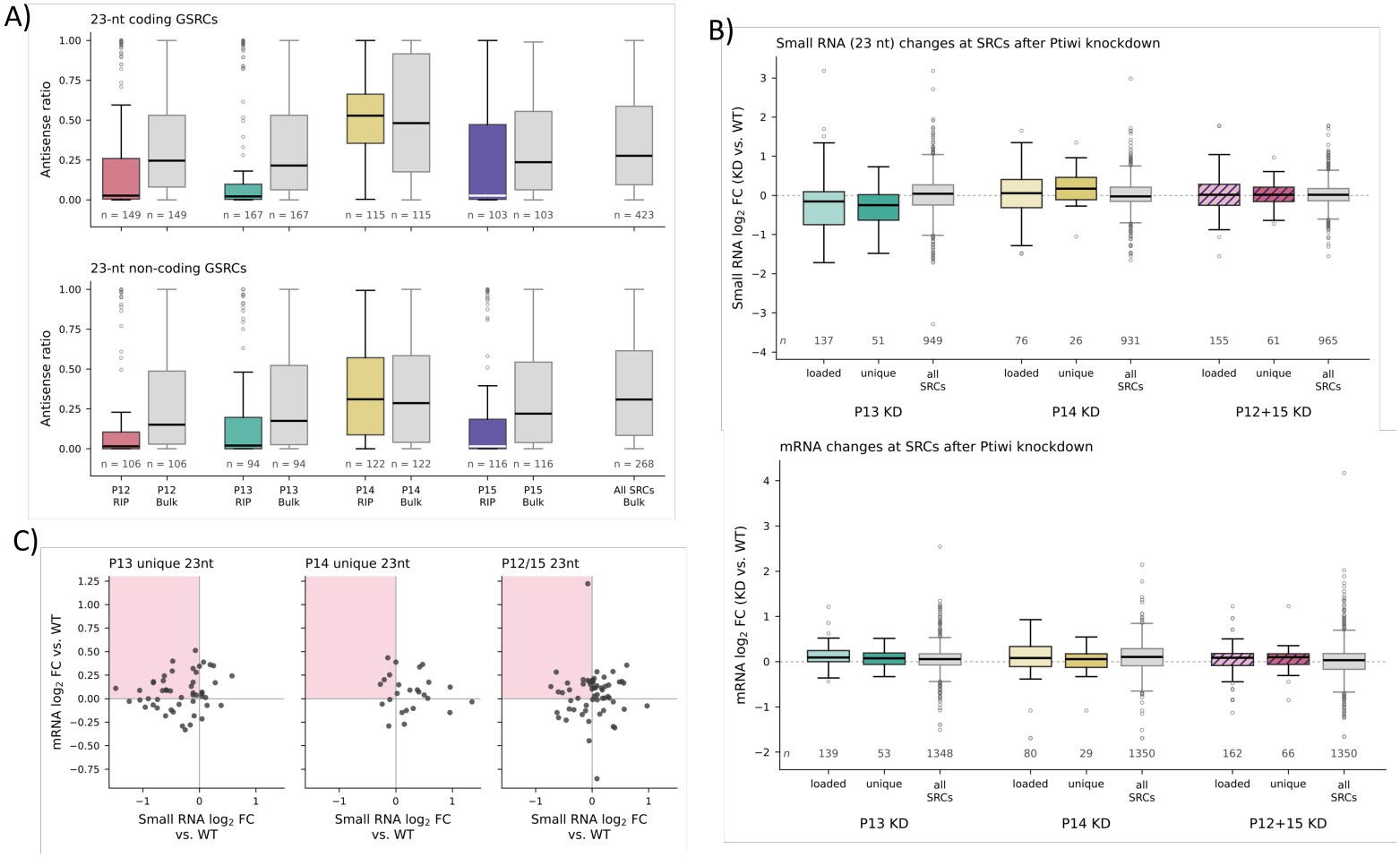
Ptiwi loaded SRCs. (A) Antisense ratio of 23-nt small RNAs at SRCs in Ptiwi RIP and bulk libraries. Box plots for coding (above) and non-coding (below) GSRCs. Boxes show the median and IQR; whiskers extend to 1.5 × IQR; open circles are values beyond the whiskers. n is given below each box. (B) Small RNA changes at SRCs after Ptiwi knockdown. Box plots of the log2 fold change of 23-nt small RNAs, relative to the ND169 control, at SRCs loaded by the depleted Ptiwi (light), uniquely loaded by it (full colour) and at all SRCs (grey). Boxes show the median and IQR; whiskers extend to 1.5 × IQR; open circles are values beyond the whiskers. n is given below each box. Below: mRNA changes at SRC-associated genes after Ptiwi knockdown. Box plots of the mRNA log2 fold change, relative to the ND169 control, at SRCs loaded by the depleted Ptiwi, uniquely loaded by it and at all SRCs. (C) Changes in 23-nt small RNA abundance versus mRNA level at GSRCs upon Ptiwi knockdown. Scatter plots of the small RNA log2 fold change (x) against the mRNA log2 fold change (y), both relative to the ND169 control, for GSRCs uniquely loaded by a Ptiwi. Each dot is one GSRC. The pink quadrant marks SRCs with reduced small RNA and increased mRNA.

We analysed gene expression after knockdown of individual Ptiwis, using knockdown of the unrelated gene ND169 as reference. Fig. 6B shows the quantification of siRNA and mRNA levels. We grouped the loci by three criteria: (i) SRCs associated with the respective Ptiwi, (ii) SRCs associated only with that Ptiwi, and (iii) all SRCs. These analyses gave no conclusive evidence that the Ptiwis directly regulate their corresponding mRNAs by RNAi. siRNA levels were reduced only upon Ptiwi13 knockdown. Even when individual GSRCs were analysed in scatter plots of sRNA against mRNA fold change (Fig. 6C), we could not identify a clear pattern of endogenous silencing, which would be indicated by lower siRNA and higher mRNA levels. Although some GSRCs fall into the quadrant of reduced small RNA and increased mRNA (pink; Fig. 6C), mRNA fold changes were generally small.

Several factors could explain the lack of a correlation between sRNA and mRNA levels in cis. First, different Ptiwis may load overlapping sets of sRNAs. As shown above for feeding-associated 1° siRNAs and for a substantial fraction of the GSRCs, such overlap could mask the effects of individual knockdowns, even for GSRCs associated with only one Ptiwi. Second, compensatory mechanisms may be activated upon Ptiwi depletion, for example through increased activity or altered loading of the remaining Ptiwis. We cannot exclude such effects, and their contribution remains unresolved. Although individual loci showed no clear correlation, the global transcriptomic response differed between the knockdowns. A principal component analysis (Supplementary Fig. S3C, right) indicates that the Ptiwi14 and Ptiwi12/15 knockdowns produce distinct transcriptomic profiles, whereas the Ptiwi13 knockdown resembles the control. Ptiwi depletion thus affects the transcriptome, although not through cis-silencing of the source genes.

### GSRC-derived siRNAs are linked to highly expressed genes and spliced mRNA

We next asked whether genes that give rise to GSRCs differ in expression from other genes. To this end, we used wild-type transcriptome data of serotype 51A cells cultured under identical conditions [46]. GSRCs associated with Ptiwi12, Ptiwi13 and Ptiwi15 derived mainly from highly expressed genes (Fig. 7A), and genes producing GSRCs were in general expressed at higher levels than genes without detectable siRNAs. This is not what would be expected if these Ptiwis acted primarily in silencing their source genes, since such targets should be found among weakly expressed or silent genes. We note, however, that small RNA clusters are more readily detected at highly expressed genes, because abundant transcripts also yield more turnover products; expression level alone therefore cannot distinguish functional siRNAs from mRNA degradation. GSRCs uniquely associated with Ptiwi14 differed, as they derived from genes with intermediate expression (Fig. 7A). Together with the more balanced strand distribution of Ptiwi14-associated siRNAs (Fig. 6A), this suggests a distinct role for Ptiwi14.

**Fig 7.**
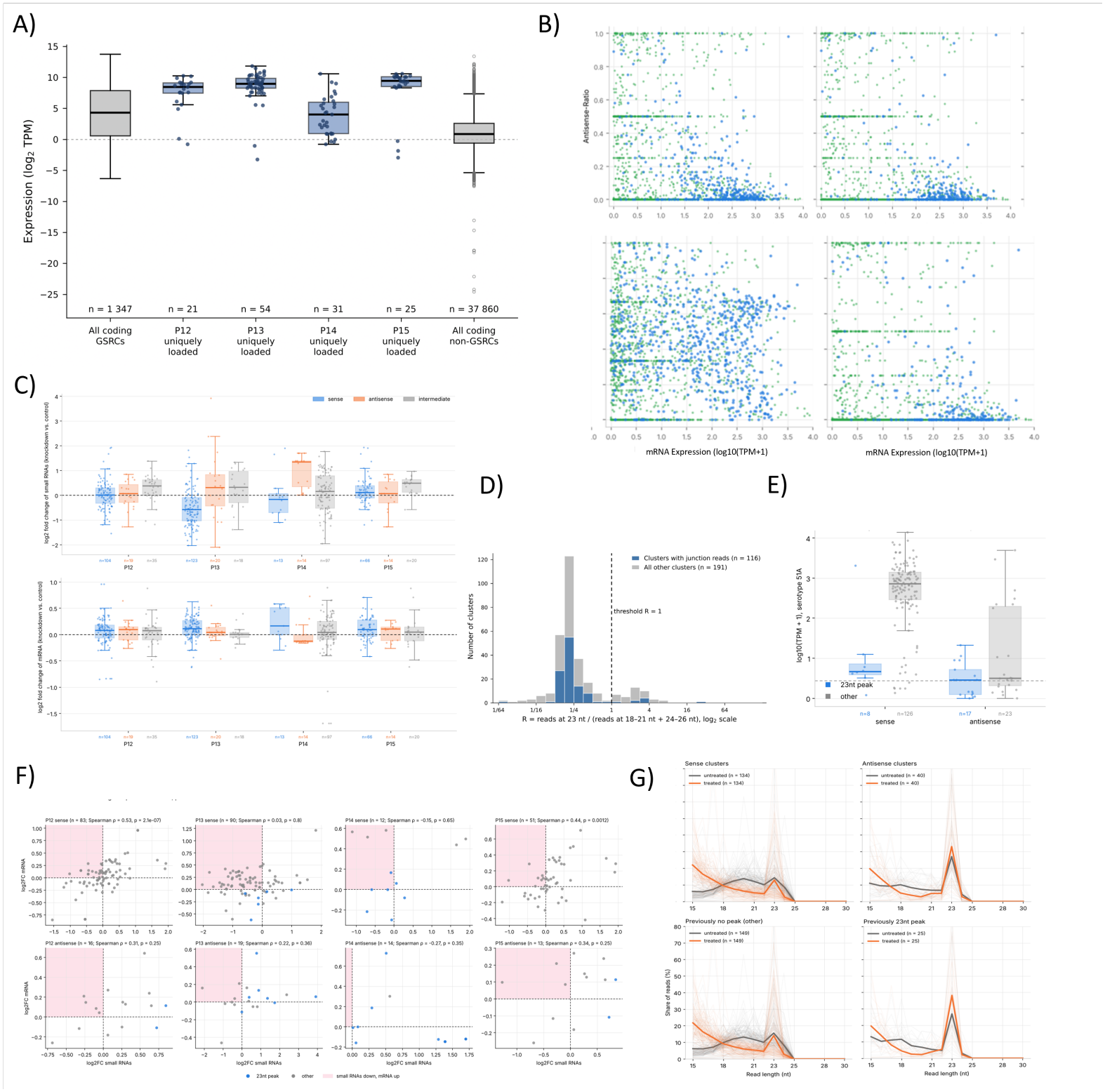
Relationship between small RNA levels and gene expression at SRCs. (A) Box plots of log2 TPM for all coding GSRCs, GSRCs uniquely loaded by P12, P13, P14 or P15, and all coding non-GSRC genes. Boxes show the median and IQR; whiskers extend to 1.5 × IQR; open circles are values beyond the whiskers in the reference groups; filled dots are all individual genes of the uniquely loaded groups. n is given below each box. (B) Scatter plots of GSRCs antisense fraction vs. mRNA level. Blue: GSRCs with reads mapping to exon-exon junctions, green: GSRCs without such reads. Data is from merged replicates. (C) Fold changes of sRNAs and overlapping mRNAs in Ptiwi knockdowns, for all clusters with > 50 reads, grouped by Ptiwi and strand-bias category (sense: AS ratio 0–0.1 in all replicates; antisense: 0.9–1; intermediate: all others). (D) SRCs were classified into clusters with and without a 23-nt peak. Blue: GSRCs with reads mapping to exon–exon junctions; grey: without. (E) mRNA expression of GSRCs with and without a 23-nt peak. (F) Read-length distribution of GSRCs dissected by strand bias and 23-nt peak in the Ptiwi-RIPs. Thin lines: individual clusters; thick lines: mean. (G) Scatter plots of log2 fold changes in mRNA expression against small RNA abundance after Ptiwi knockdown, relative to the ND169 control. GSRCs with a 23-nt peak, categorized as above, are indicated in blue. (H) Length profiles of siRNAs mapping to GSRCs in untreated and periodate-treated samples. Thick lines: mean; thin lines: individual clusters.

To test whether mRNA itself serves as a source of these siRNAs, we identified small RNA reads spanning exon–exon junctions of the corresponding genes and classified GSRCs by the presence or absence of such reads (see Methods). We then related the antisense fraction of each GSRC to the expression level of its gene (Fig. 7B). For Ptiwi12, Ptiwi13 and Ptiwi15, sense-dominated GSRCs with junction-spanning reads accumulated among highly expressed genes, consistent with spliced mRNA being a source of these small RNAs. This trend was less pronounced for Ptiwi14.

We next focused on GSRCs with a clear strand bias. To obtain reliable antisense fractions, we restricted this analysis to GSRCs with at least 50 reads and defined sense GSRCs (antisense fraction 0–0.1 in all replicates), antisense GSRCs (antisense fraction 0.9–1 in all replicates) and intermediate GSRCs (all others; Supplementary Fig. S4). None of these groups showed the combination of reduced small RNA and increased mRNA levels upon knockdown of the respective Ptiwi that would indicate canonical silencing, and this also applied to antisense GSRCs (Fig. 7C).

Although the analyses above were based on 23-nt reads only, a broad read-length distribution at a given locus may indicate degradation products rather than processed siRNAs. We therefore separated GSRCs with a distinct 23-nt peak from those with broad or differently positioned length distributions, using the ratio R of 23-nt reads to reads of 18–21 nt and 24–26 nt (R *≥* 1; Fig. 7D; see Methods and Supplementary Fig. S5A, B). GSRCs with a 23-nt peak derived from genes with lower expression levels than the remaining GSRCs (Fig. 7E). A 23-nt peak was particularly frequent among antisense GSRCs (Fig. 7F). Even GSRCs with a 23-nt peak, however, showed no consistent increase in mRNA levels upon Ptiwi knockdown (Fig. 7G).

To examine whether the 23-nt class is preferentially protected, we compared read-length profiles of GSRC-derived small RNAs in untreated and periodate-treated libraries (Fig. 7G). Periodate treatment increased the 23-nt peak for sense GSRCs and for GSRCs without a 23-nt peak in the Ptiwi-RIPs, whereas antisense GSRCs and GSRCs with a 23-nt peak already showed a pronounced 23-nt peak without treatment. Thus, even at loci dominated by broadly distributed sense reads, a 23-nt subpopulation carries a 3*^′^*-terminal modification consistent with 2*^′^*-O-methylation. Because these libraries were prepared from bulk RNA of dsRNA-fed cultures and not from Ptiwi-RIPs, they do not directly report on Ptiwi loading.

In summary, neither strand bias, small RNA abundance, Ptiwi association nor read-length profile identified a group of GSRCs with signs of endogenous silencing by these four Ptiwis. The association with highly expressed genes, the presence of junction-spanning reads and the broad length distributions of small RNAs bound by Ptiwi12, Ptiwi13 and Ptiwi15 (Fig. 5A) are consistent with a substantial contribution of mRNA turnover products to their endogenous small RNA populations. It is nevertheless notable that the same Ptiwis accept broadly distributed endogenous small RNAs while binding precisely 23-nt siRNAs in the feeding pathway. The methylated 23-nt subpopulation may represent a distinct, stabilized class of endogenous siRNAs, although we found no evidence that it regulates its source transcripts in cis.

### Cluster22 is a non-coding RNA locus with apparently Dicer-independent siRNA production

Cluster22 produces exceptionally abundant small RNAs and therefore deserves a closer look. Total RNA-seq data revealed a transcript of about 300 nt from this locus. It has no apparent ORF, and we therefore classified it as a long non-coding RNA (lncRNA). The associated siRNAs map mainly to the strand opposite to the lncRNA and are distributed like those of a miRNA-producing locus (Fig. 8A), although miRNAs have not been described in *Paramecium* [8]. We defined four individual siRNA stacks, which show a pronounced 23-nt size peak and are mostly antisense to the lncRNA (Fig. 8A). When we mapped these stacks onto the predicted secondary structure of the antisense transcript, siRNA accumulation appeared to coincide with double-stranded regions of the RNA (Fig. 8B). Cluster22 siRNAs have previously been reported to accumulate independently of Dcr1 [51]. We therefore asked whether other Dicer or Dicer-like proteins contribute to their biogenesis. Northern blots of Dicer knockdown cultures (Dcr1–3 and Dcl1–4) showed no reduction in Cluster22 siRNAs, which argues against a role of the other Dicer-family proteins tested (Fig. 8C). In contrast to feeding-associated 1° siRNAs, Cluster22-derived siRNAs showed a strand-specific pattern after periodate oxidation, with evidence of 2′-O-methylation restricted to the antisense strand (Fig. 8D). The Cluster22 siRNAs recovered from all four Ptiwis were predominantly antisense (Fig. 8E), that is, they derive mainly from the strand that is methylated in bulk RNA. Furthermore, the abundance of Cluster22 siRNAs and of the lncRNA were inversely related in RDR2 mutant cultures: the lncRNA accumulated to high levels when Cluster22-derived siRNAs were depleted (Fig. 8F). This points to a negative relationship between the lncRNA and its associated endogenous siRNAs. The four Ptiwis also differed in their size preferences for Cluster22-derived siRNAs, with a prominent 22-nt peak for Ptiwi12 and Ptiwi15 (Fig. 8G). Despite sharing Cluster22 siRNAs, the individual Ptiwis therefore appear to prefer different siRNA populations. In summary, Cluster22 is a unique endogenous small RNA locus that produces highly abundant, Dcr1-independent siRNAs. It is the only locus in this study for which we observed a clear inverse relationship between the abundance of a long RNA, here an lncRNA, and that of endogenous small RNAs associated with all four Ptiwis (Fig. 8H).

**Fig 8.**
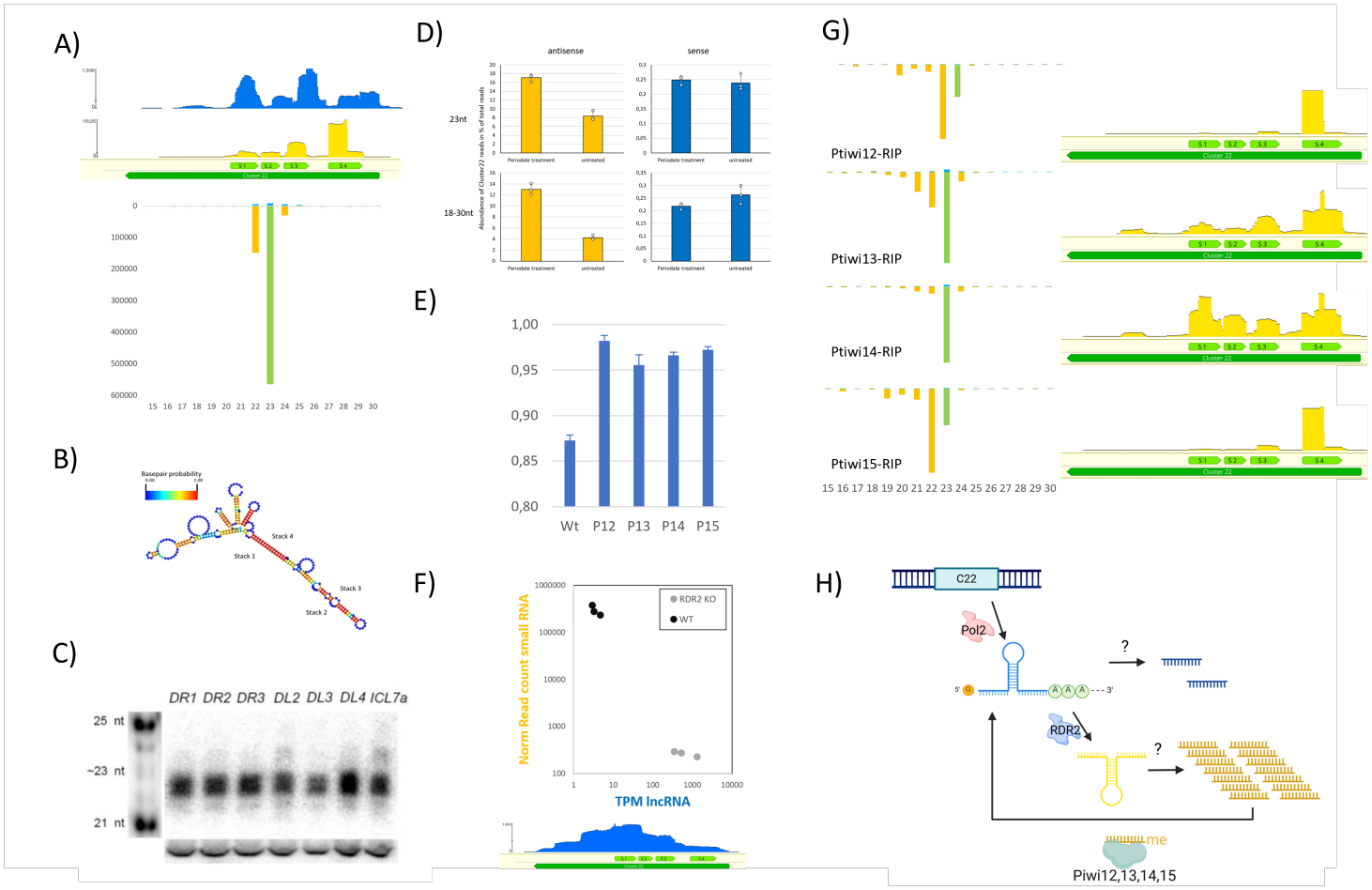
Analysis of the endogenous Cluster22. (A) Coverage tracks of small RNA reads (wild type) mapping to the non-coding Cluster22 locus (sense, blue; antisense, yellow), with four regions of small RNA accumulation (stacks 1–4). Read-length distributions are shown below, with 23-nt siRNAs in green. (B) RNAfold prediction of the secondary structure of the Cluster22 antisense transcript, with nucleotides colored by base-pairing probability and the positions of stacks 1–4 indicated. (C) Northern blot of Cluster22-derived small RNAs after knockdown of Dcr1–3 and Dcl1–4, with ICL7a knockdown as control. Antisense small RNAs were detected with a sense oligonucleotide. (D) Quantification of sense and antisense Cluster22 siRNAs after periodate treatment (mean ± s.d., three replicates). (E) Antisense fractions of Cluster22-derived siRNAs from the Ptiwi-RIP samples (mean ± s.d.). (F) Relationship between Cluster22 siRNA abundance and expression of the Cluster22-associated lncRNA in wild-type and RDR2 mutant lines (scatter plot). (G) Read-length distributions of Cluster22-derived small RNAs from the Ptiwi-RIP samples (sense, blue; antisense, yellow), with the corresponding coverage of antisense reads on the right; additional replicates are shown in Supplementary Fig. S6. (H) Proposed model of Cluster22 siRNA biogenesis and lncRNA silencing: after transcription of the ncRNA, RDR2 synthesizes a complementary RNA that is processed into small RNAs by an unidentified nuclease. The siRNAs are loaded into Ptiwi proteins and are proposed to mediate silencing of the lncRNA.

## Discussion

Our data show that the four vegetative Ptiwis are loaded with small RNAs from remarkably diverse sources, both with respect to the type of precursor and to the involvement of Dicer: Ptiwi-associated small RNAs derive from Dicer-processed dsRNA, from an lncRNA, from mRNA and from fragments of various other functional RNAs. Ptiwi14 stands out in our analyses, possibly because its macronuclear localization gives it access to different RNA populations than the cytosolic Ptiwis. Because many of the Dicer-independent small RNAs are fragments of long single-stranded RNAs, single-stranded precursors also appear to be loaded. The broad read-length distributions at most SRCs argue against a strict length preference of the Ptiwis themselves; rather, 23-nt molecules may be preferentially stabilized once bound. The sharp 23-nt peak of feeding-induced 1° siRNAs therefore most likely reflects Dicer processing and not trimming by the Ptiwi proteins.

### Possible functional separation of 1° and 2° feeding siRNAs

Two findings on feeding-induced siRNAs and their association with individual Ptiwis stand out. First, all four Ptiwis bind 1° siRNAs. This agrees with the earlier finding that Ptiwi12, Ptiwi13 and Ptiwi15 are required for efficient reporter silencing upon dsRNA feeding [7], but is surprising for Ptiwi14, which is not required for the silencing phenotype. Our data further show that the strength of the silencing phenotype follows the abundance of 1° siRNAs. This differs from dsRNA-feeding RNAi in *C.elegans*, where 1° siRNAs initiate the response by guiding RDE-1-mediated target recognition and RDR-dependent amplification: 2° siRNAs bind downstream Argonautes and are the main effectors of silencing [52]. Second, the biological function of 2° siRNAs in *Paramecium* is still unknown. Their enrichment in Ptiwi14, together with the reported dispensability of Ptiwi14 for the feeding-induced silencing phenotype [7], suggests a functional separation of the two siRNA classes. The nuclear localization of Ptiwi14 supports the idea that 2° siRNAs act in a way that is spatially and mechanistically distinct from post-transcriptional gene silencing. In *Paramecium*, 1° and 2° siRNAs may thus engage distinct effector pathways and not represent successive stages of one silencing pathway, as they do in nematodes.

### Loading of Dicer-generated siRNAs into vegetative PIWI proteins

Across feeding-induced RNAi, endogenous SRCs and Cluster22, the small RNA populations associated with the Ptiwis suggest a permissive mode of small RNA loading with respect to several small RNA features. The association of Ptiwi14 with 1° siRNAs is particularly interesting because Ptiwi14 does not appear to contribute to the feeding-induced silencing phenotype. The loading of identical or very similar 1° siRNA populations into functionally distinct Ptiwis raises the possibility that these siRNAs engage different downstream pathways depending on their effector protein. We speculate that Ptiwi14-associated 1° siRNAs contribute to the production of 2° siRNAs, possibly in the nucleus.

More generally, loading of 1° siRNAs into PIWI-clade Argonautes is of mechanistic interest because it combines Dicer-dependent siRNA biogenesis with PIWI-mediated effector functions. We have shown previously that exogenously supplied dsRNA is not a direct Dicer substrate [19]. Dicer instead processes duplexes formed between the exogenous RNA and complementary strands made by RDRs. Despite their conserved catalytic motifs, Ptiwi12, Ptiwi13 and Ptiwi15 bind both strands of Dicer-generated siRNAs, which suggests that strand selection is less stringent than in canonical siRNA pathways. Sense and antisense siRNAs nevertheless differ in their 3′-end modifications, as non-templated uridylation mainly affects sense-oriented siRNAs. Strand discrimination may therefore occur through differential maturation or stability and not only during initial loading. Such a mechanism could contribute to the strand-specific retention or turnover of PIWI-associated siRNAs. Our sequencing data indicate that a fraction of 1° siRNAs, irrespective of their origin, resists periodate oxidation and therefore carries a 3′-terminal modification consistent with 2′-O-methylation. This differs from our earlier results, in which we were unable to find evidence for 2′-O-methylation of 1° siRNAs with strand-specific oligonucleotide probes on Northern blots after periodate oxidation [15]. We speculate that the earlier Northern blots with two short oligonucleotides were too insensitive to detect the corresponding siRNAs. Our sequencing analysis also does not allow a final quantitative conclusion on whether all 1° siRNAs are methylated or only a fraction. The ability of vegetative Ptiwis to bind small RNAs from both Dicer-dependent and apparently Dicer-independent pathways is intriguing from an evolutionary perspective. In many animals, AGO- and PIWI-mediated pathways are functionally separate, whereas *Paramecium* PIWI proteins appear to accommodate small RNAs of fundamentally different biogenesis. The association of PIWI-clade Argonautes with Dicer-independent small RNA pathways in animals may thus reflect evolutionary specialization and not an intrinsic constraint of PIWI proteins.

### Endogenous PIWI-associated siRNAs and the canonical silencing model

A substantial fraction of endogenous PIWI-associated siRNAs consists of sense-oriented small RNAs from highly expressed genes. Our genome-wide analyses gave no evidence for widespread repression of the corresponding source transcripts, which raises the question of what these putative mRNA-derived sense siRNAs do. Ptiwi14 again differs from the other Ptiwis, because its endogenous siRNAs are more evenly split between sense and antisense. Even for SRCs associated only with Ptiwi14, we found no systematic inverse relationship between siRNA and transcript abundance that would indicate gene silencing. The biogenesis of sense siRNAs from expressed genes is not understood. Given the relaxed strand selection we observed for Dicer-generated siRNAs, the pronounced sense bias of many endogenous SRCs is difficult to reconcile with conventional Dicer-dependent processing of double-stranded precursors. These siRNAs may instead originate from direct processing of single-stranded transcripts, which is consistent with the exon–exon junction reads recovered from these clusters (Fig. 7B). This fits our observations at the Cluster22 locus, where apparently Dicer-independent production points to an as yet unidentified nuclease. The length distribution shows that Cluster22-derived small RNAs bound by Ptiwi12 and Ptiwi15 accumulate preferentially at 22 nt, in contrast to the precisely defined 23-nt 1° siRNAs of feeding-induced RNAi. Because Dicer processing determines the latter length, Ptiwi12 and Ptiwi15 appear to have a relaxed length preference, which matches the broader length distributions of their small RNAs (e.g. Fig. 5A). Collectively, our data are consistent with vegetative Ptiwis accommodating small RNAs from single-stranded precursors as well as from Dicer-generated duplexes, so that their association with small RNAs is not restricted to one biogenesis pathway. The most unexpected finding of our study may be that we could not identify an unambiguous example of endogenous protein-coding gene silencing by the investigated Ptiwis under vegetative growth, although these Ptiwis mediate efficient silencing upon dsRNA feeding. One possible explanation is that efficient silencing requires a sufficiently high abundance of antisense siRNAs. In case of feeding, the massive production of antisense siRNAs may exceed a threshold for efficient target repression, and also for Cluster22, which is the most abundant SRC with small RNA levels similar to feeding siRNAs, the high abundance of antisense siRNAs may account for the low level of the corresponding ncRNA. Silencing may thus require antisense siRNAs to exceed an abundance threshold, a notion supported by recent findings on *Drosophila* Piwi, where piRNAs must reach a certain abundance to become functional [53]. Most endogenous SRCs may not generate enough antisense siRNAs to cause detectable silencing. Alternatively, other members of the expanded Ptiwi family may mediate endogenous gene silencing. The predominance of sense-oriented siRNAs across endogenous SRCs in the bulk small RNA analyses, however, argues against widespread antisense siRNA-mediated repression of protein-coding genes during vegetative growth. The absence of detectable endogenous gene silencing raises the possibility that vegetative PIWI proteins help to maintain gene expression. Our data do not establish a direct causal relationship between sense siRNAs and transcript abundance, but they question the assumption that endogenous Argonaute-associated small RNAs act mainly as negative regulators of gene expression. The preferential association of Ptiwi12, Ptiwi13 and Ptiwi15 with small RNAs from highly expressed genes resembles the CSR-1 pathway of *C.elegans*. CSR-1 binds endogenous 22G-RNAs complementary to thousands of germline-expressed protein-coding genes, and its highest-confidence targets are particularly highly expressed [54, 55]. CSR-1 has been implicated in maintaining active transcriptional states and in fine-tuning transcript abundance and not in widespread gene silencing [56, 57]. Its small RNA biogenesis is coupled to mRNA translation, and its catalytic activity mainly contributes to 22G-RNA biogenesis and causes detectable post-transcriptional repression of only a subset of its targets [58]. Despite these similarities, the orientation of the associated small RNAs differs markedly. CSR-1 loads antisense 22G-RNAs made by RDRs, whereas the endogenous siRNAs of Ptiwi12, Ptiwi13 and Ptiwi15 are mainly sense-oriented. This orientation precludes canonical sequence-specific targeting of their source mRNAs by base pairing. Whether these sense siRNAs take part in alternative mechanisms of gene regulation or reflect a specialized mRNA processing pathway remains open. Earlier studies suggested a regulatory function of mRNA in maintaining exclusive expression of serface antigens [59] which may be medited by mRNA dereived siRNAs.

*Paramecium* may therefore make only limited use of constitutive siRNA-mediated silencing to regulate endogenous protein-coding genes during vegetative growth. This may differ in sexual development. Solberg et al. showed that the developmentally expressed Ptiwi08 binds antisense 23-nt siRNAs and contributes to the removal of specific transcripts during post-zygotic development [20]. The protein-coding potential of these transcripts is unclear, but the authors found a pronounced inverse relationship between small RNA and target transcript abundance. We could not establish such a relationship for any vegetative Ptiwi at endogenous protein-coding loci. Endogenous siRNA-mediated silencing could also be activated only by specific physiological or environmental stimuli. In *C.elegans*, endoplasmic reticulum (ER) stress activates an RDE-1-dependent pathway, termed ER-associated RNA silencing (ERAS), that contributes to ER homeostasis [60]. Vegetative Ptiwis in *Paramecium* may likewise act in inducible and not in constitutively active silencing pathways.

Another aspect to consider is the recently reported association between SRCs and age-associated chromosome fragmentation in *Paramecium*. As the heterogeneity of polyploid macronuclear chromosomes increases during clonal aging, Matsubara et al. identified an association of SRCs with age-dependent chromosomal breakage sites prone to de novo telomere addition [61]. Although the underlying molecular mechanisms remain elusive, their data indicate that chromosome breakage preferentially occurs at highly expressed genes. Interpreting this observation is particularly challenging in light of the unconventional chromatin organization and transcriptional machinery of *Paramecium*. In contrast to many other eukaryotes, highly expressed genes in *Paramecium* exhibit substantially higher nucleosome occupancy than weakly transcribed or transcriptionally silent loci. Moreover, histone modifications typically associated with transcription initiation exhibit non-canonical distributions across broad chromatin domains [62], and the RNA polymerase II transcription machinery is highly divergent, notably lacking most canonical basal transcription factors [63].

Against this background, the convergence of high transcriptional activity, elevated nucleosome occupancy, susceptibility to age-associated chromosome fragmentation, and, as demonstrated here, the accumulation of sense siRNAs raises the intriguing question of whether these features are mechanistically interconnected or represent independent consequences of high transcriptional activity. Dissecting these relationships may provide important insights into the biological function of sense siRNAs and their potential involvement in somatic genome homeostasis.

### Functional redundancy and plasticity of vegetative Ptiwi proteins

The extensive overlap between the 1° siRNA populations of Ptiwi12, Ptiwi13 and Ptiwi15 suggests considerable functional redundancy among these proteins in feeding-induced RNAi. This agrees with a forward genetic screen for feeding-RNAi-deficient *Paramecium* mutants, which identified several mutations in Dicer and RDR genes but none in individual Ptiwi genes [51]. Similar redundancy may apply to endogenous SRCs and could limit our ability to detect endogenous gene silencing upon depletion of individual Ptiwis. We therefore analysed SRCs that are preferentially or exclusively associated with individual Ptiwis. Depletion of a single Ptiwi may nevertheless redistribute its siRNAs among the remaining Ptiwis and thereby compensate for the loss. Compensatory loading among Argonautes has also been described in *C.elegans*: loss of WAGO-1, WAGO-3 or WAGO-4 did not lead to loss of their 22G-RNAs, which suggests that other WAGO proteins can accommodate these small RNAs [64, 65]. The authors also concluded that many Argonaute-associated small RNAs have no detectable effect on the expression of their predicted targets, which raises questions about their biological significance. As in our study, potential regulatory relationships in these analyses are identified mainly through sequence complementarity between small RNAs and their putative targets. We therefore cannot exclude regulatory effects on transcripts other than the source transcripts, particularly if target recognition involves partial complementarity or regulatory mechanisms that do not directly affect steady-state transcript levels. Our study shows a discrepancy between the experimentally induced silencing capacity of vegetative PIWI proteins and their apparent physiological activities in *Paramecium*. These proteins mediate efficient gene silencing when supplied with abundant antisense siRNAs, but their endogenous small RNA populations are dominated by sense siRNAs from actively expressed genes, and we found no widespread repression of the source transcripts. The vegetative Ptiwis also show considerable plasticity, both in the small RNA populations they accommodate and in their apparent regulatory functions. Together with the possible functional separation of 1° and 2° siRNAs and the ability of PIWI proteins to accommodate small RNAs of different biogenesis, these findings are at odds with a strictly silencing-centred view of Argonaute function. Argonaute proteins may serve as a versatile platform through which RNA-derived information is integrated into distinct regulatory processes, and not be defined only by their ability to repress complementary transcripts. Defining the biogenesis and activities of endogenous sense siRNAs will therefore be essential to understand the functional diversification of PIWI-clade Argonautes and may reveal fundamentally different modes of small RNA-mediated regulation.

## Acknowledgments

This work was supported by grants from the German Research Council by the DFG Research Infrastructure NGS CC (project 407495230) as part of the Next Generation Sequencing Competence Network (project 423957469). Sample sequencing was carried out at the Competence Centre for Genomic Analysis (Kiel). M.P. received a doctoral scholarship from the German Academic Scholarship Foundation (Studienstiftung des deutschen Volkes). We acknowledge Simone Marker for assistance with Northern Blotting and we acknowledge Sebastien Santini (CNRS/AMU IGS UMR7256) and the PACA Bioinfo platform for the availability and management of the phylogeny.fr website. Claude-Science (Opus 5.5; Anthropic, 2026) was used to assist with language editing and generation of graphs. The authors reviewed and revised all suggestions, verified technical accuracy, and take full responsibility for the final content.

