## Supplementary Data for "Beyond gene silencing: *Paramecium* Piwi proteins load siRNAs permissively from diverse sources and diverge in endogenous functions"

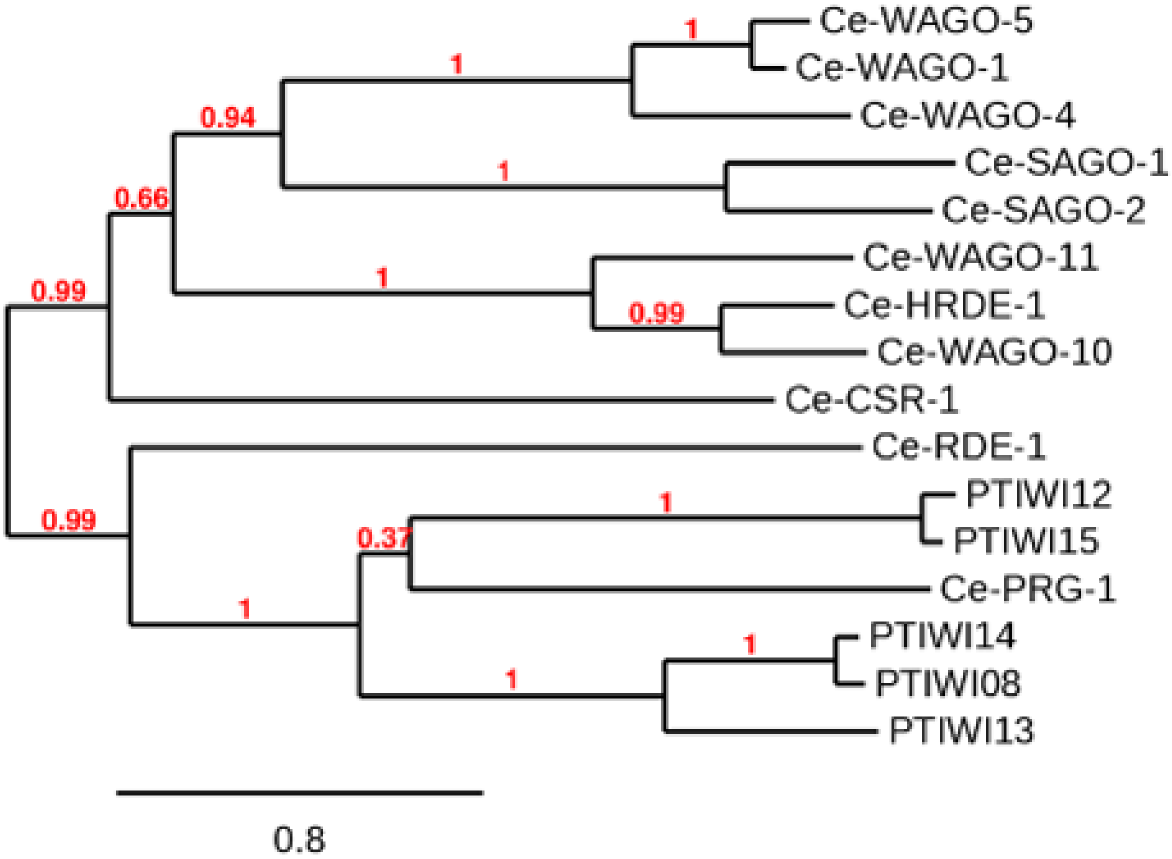


**Suppl. Fig. S1**: Phylogenetic tree of the five *Paramecium* Ptiwi proteins as well as different *C. elegans* Ago proteins. Approximate likelihood ratio support values for individual branches are indicated in red.
UniProt Acc. Nrs of proteins included are: Wago-4: 062275; Wago-5: D9N120; Prg-1: P90786; Wago1: Q21770; WAGO-10: Q9TXN7; WAGO11: A8XZY0; CSR-1: H2KZD5; RDE-1 G5EEHo; HRDE-1 Q09249; SAGO1- A0A0T7ClX3_CAEEL; SAGO-2: AOAOU1RML5_CAEEL

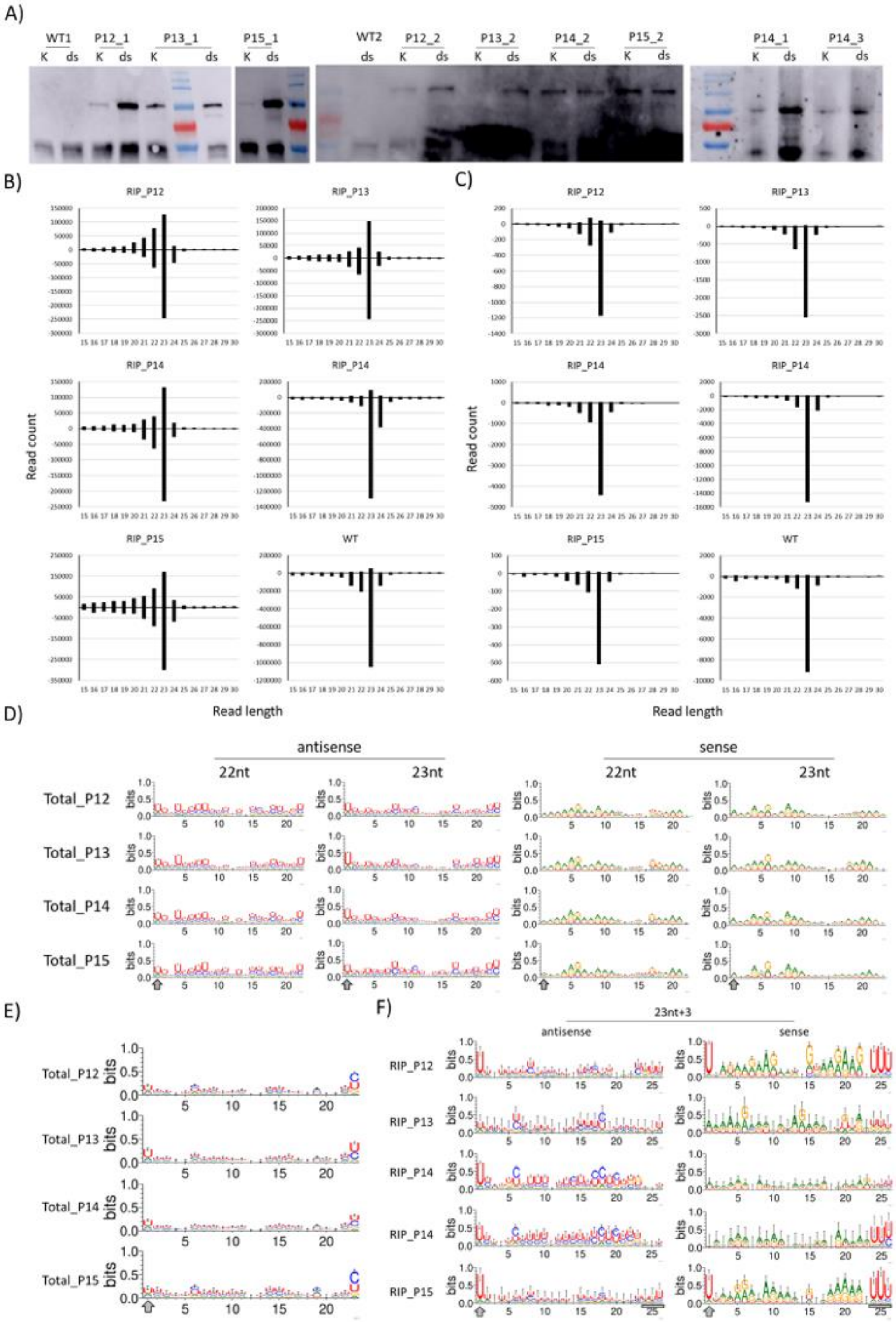


**Suppl. Fig. S2** A) Western blot analysis of RNA IP samples from *Klebsiella* (K) and dsRNA (ds) fed transgenic cultures expressing FLAG-Ptiwi fusion proteins (labeled as PXX for the respective Ptiwi) as well as WT cultures as a mock control. B) Read length distribution of 1°siRNA from additional RNA IP Ptiwi replicates not displayed in main figures as well as a wildtpe totalRNA read length distribution for reference. C) Read length distribution of 2° siRNA from additional RNA IP Ptiwi replicates not displayed in the main figure as well as a wildtype total RNA read length distribution as a reference. D) Sequence logo analysis of 1° feeding siRNAs from totalRNA derived from cell cultures expressing FLAG-Ptiwi fusion proteins. Analyzed were reads with a length of 22nt and 23nt. Reads with sense- and antisense-orientation to the target gene were separated. The position of the 5'U preference is labeled using a grey arrow below. E) Sequence logo analysis of 2° feeding siRNAs from totalRNA derived from cell cultures expressing FLAG-Ptiwi fusion proteins. Analyzed were reads with a length of 23nt and antisense-orientation to the target gene. The position of the 5'U preference is labeled using a grey arrow below. F) Sequence logo analysis of non-templated nucleotides for additional replicates of RNA Ptiwi IPs not displayed in the main figure. Reads with 26nt in length (representing 23nt siRNAs plus three non-templated nucleotides) were analyzed. Sense- and Antisense-orientated reads were separated. The position of the 5'U is labeled with a grey arrow, the position of the three non-templated nucleotides is labeled with a grey bar below.

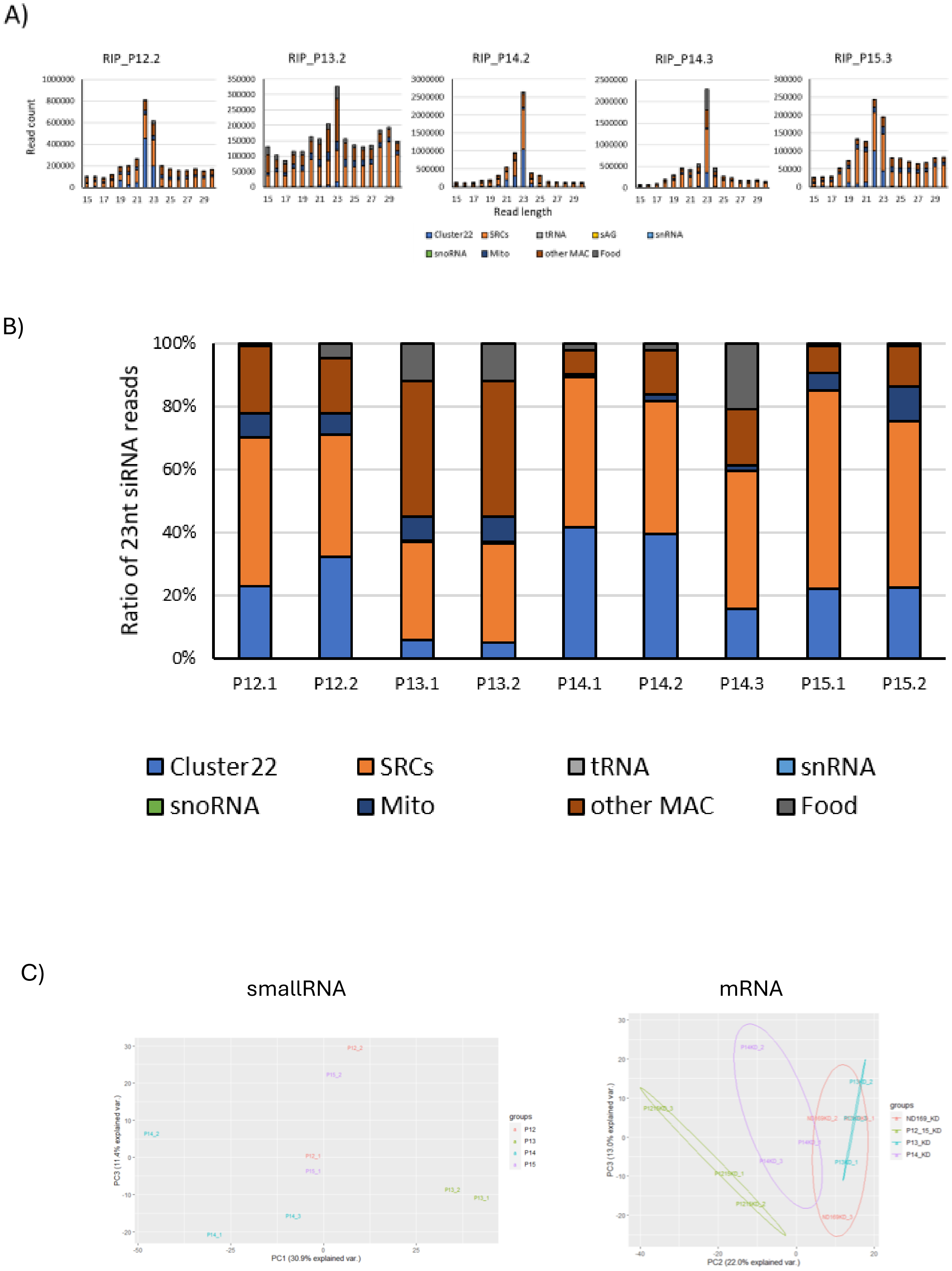


**Suppl. Fig. S3**: A) Read length distributions of additional Ptiwi RNA IP replicates not displayed in the main figure. RNA IP samples were consecutively mapped to endogenous sequences representing different RNA origins (represented by color coding). B) Percentage of Ptiwi-RIP reads to different genomic loci. C) left: PCA analysis of SRC abundance in different Ptiwi RNA IP samples. List of TPM values based on mapping of 23nt siRNA (right) reads were used to generate PCA plots. Right: PCA analysis of poly-A enriched libraries from Ptiwi knockdown

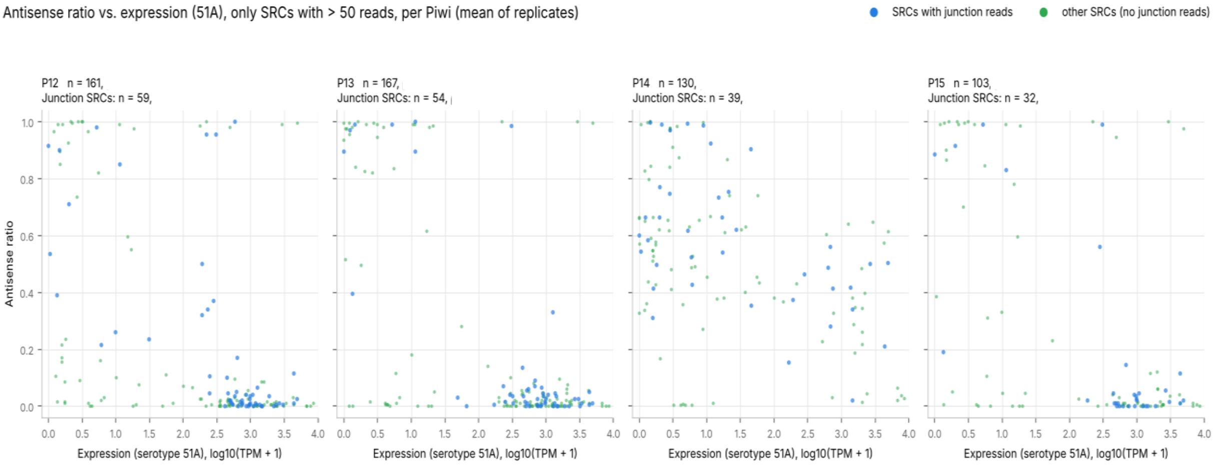


**Suppl. Fig. S4**: Relation between the antisense (AS) ratio of small-RNA clusters (SRCs) and the wild-type expression (serotype 51A) of the overlapping genes; SRCs with reads on exon junctions are highlighted. This analysis shows only GSRCs with mroe than 50 small RNA reads.

A)

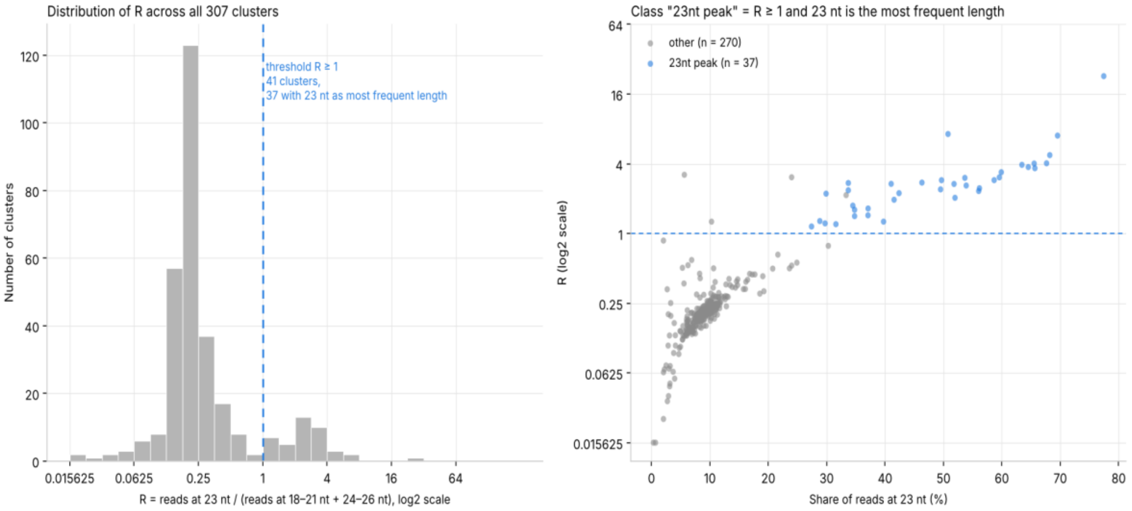


B)

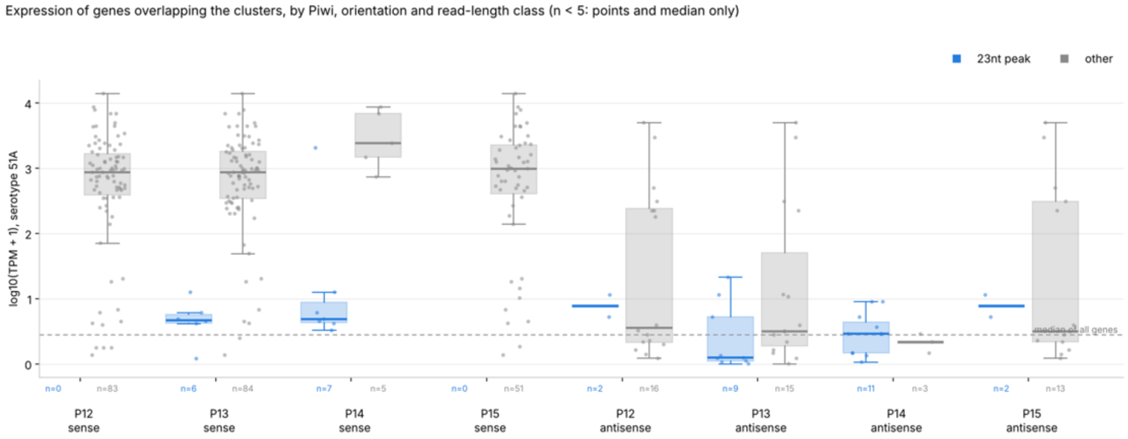


**Suppl. Fig. S5**: Classification of 23nt peak GSRCs. (A) Distribution of analyzed SRCs: limitation: (i) more than 50 siRNA read per cluster (ii) 0-0,1& 0,9-1 antisense fraction. We define $R \geq 1$ as a 23 nt peak. (B) Gene Expression of Genes associated with GSRCs from above described categories.

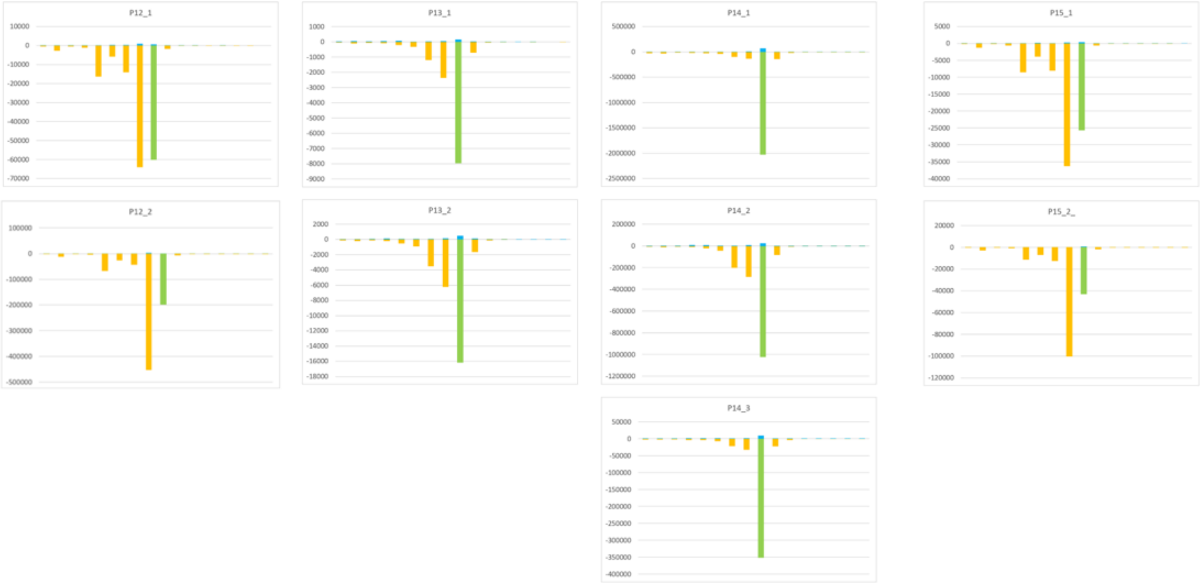


**Suppl. Fig.S6**: Read length distribution of RNA IP reads from different Ptiwi IP replicates mapping to the entire Cluster22 sequence. Distributions are displayed in read counts per read length for each replicate. Negative read counts represent antisense orientated reads colored in Yellow, while positive read counts represent sense reads colored in blue. For easier comparison, the 23 nt antisense position in colored in green.
